# Public perceptions of animals resemble storytelling archetypes

**DOI:** 10.64898/2026.12.15.774224

**Authors:** Tuan Nguyen, Maarten P. M. Vanhove, Diogo Veríssimo, Luc Janssens de Bisthoven, Emmanuel Abwe, Maxwell Barson, Hocein Bazairi, Özgün Emre Can, Pradeep Kumar Dubey, Enoutchy Fabrice Bouah, Wilmien J. Luus-Powell, Kawtar Machhour, Pascal Mulungula Masilya, Cosmas Nzaka Munga, German Augusto Murrieta Morey, Edward Netherlands, Linh Ha Nguyen, Albert Otieno Owino, Sean E. H. Pang, Rodrigue Orobiyi Edéya Pèlèbè, Fortunate M. Phaka, Cong Anh Phan, Miguel Rubio-Godoy, Vijayan Jithin, Tamuka Nhiwatiwa, Robert Malina

## Abstract

Conservation efforts focus on a small subset of biodiversity, yet public perceptions underlying this taxonomic bias remain largely unexplored at scale. To systematically investigate public perceptions across the animal kingdom, we created the World Archives of Species Perception animal database (WASP-A), containing over 730,000 public ratings of six perceptual attributes for 1,973 species representing animal diversity. Perception was heterogeneous across perceivers and species but could be broadly represented by six archetypes resembling storytelling characters. Although species were perceived as threatened on average, those with higher beauty, cuteness, and intelligence were systematically perceived as more threatened and ecologically important. This misperception may disadvantage highly threatened species in less appealing groups like most invertebrates. By illuminating public perceptions across the animal kingdom, we contribute to correcting one of the most challenging biases in biodiversity conservation.

---

Current conservation efforts primarily focus on a very limited subset of species, often charismatic megafauna like the giant panda, tiger, or the bald eagle. This approach rests on the premise that charismatic species are effective at garnering public attention and resources for conservation, and that these resources can, through shared habitat, also benefit co-occuring species. However, it has also led to unintended taxonomic bias—the imbalanced human considerations across taxa—creating large disparity in resources, attention, and knowledge between the privileged few species and the neglected majority of biodiversity. The manifestations of taxonomic bias have been widely documented across many aspects of conservation, ranging from conservation communication and public preferences to skewing conservation funding, species regulation, and scientific research away from megadiverse and threatened groups like invertebrates and plants (*1*–*7*). Yet, our knowledge of the perceptual factors driving taxonomic bias and public preference of species across the tree of life remains piecemeal and fragmented, limiting the options to navigate the trade-off between taxonomic bias and public support needed to foster more holistic biodiversity conservation.

To provide a more comprehensive, kingdom-wide picture of how the public perceives animal species, we developed the World Archives of Species Perception’s public perception of animals (WASP-A) database, containing over 730,000 data points of public ratings for 1,973 animal species. We selected six perceptual attributes (Beauty, Cuteness, Dangerousness, Intelligence, perceived Ecological Importance, and perceived Conservation Status), representing different perceptual dimensions of species traits, ecological values, and threat. Previous public perception studies have often focused on a small number of perceived traits, narrow taxonomic scope, and specific human groups, in part due to the limited resources for data collection. More recently, comprehensive efforts to study public perception of biodiversity at the scale of taxonomic groups are emerging, which to date have covered reef fishes (*8*), birds (*9*), and butterflies (*10*). WASP-A further contributes, to the best of our knowledge, the most taxonomically-diverse database on public perception of the animal kingdom.

Using this database, we investigated the public perceptual structure and identified six archetypes of public perception of animals. Furthermore, we explored the association between perceptions of species traits with ecological values and conservation status. Our findings offer insights into the complex patterns in human perceptions of animals and the aesthetic-driven biases affecting conservation. By providing a comprehensive mapping of public perception of species across the animal kingdom and highlighting how these perceptions relate to conservation-relevant judgment, we contribute the foundation to correct one of the most challenging biases in biodiversity conservation.

## Public perception of animals

### Patterns at the animal group level

Across the full range of species sampled to represent the broad animal kingdom, mammals and birds were perceived as the most beautiful (estimated mean Beauty 5.57 and 6.37, *p* < 0.001) and the cutest (estimated mean Cuteness 5.87 and 6.09, *p* < 0.001), with birds (not mammals) rated highest on both scales, on average (**Fig. 1**). This was because perceived Beauty and Cuteness of birds were consistently high across bird orders, whereas only some mammal orders, such as Proboscidea (elephants) or Lagomorpha (rabbits and hares), excelled on these scales while other orders, such as Chiroptera (bats) or Cingulata (armadillos), were rated lower, on average (**Fig. 1** and **Data S1**). All other animal groups were perceived slightly negatively overall (estimated means < 5, *p* < 0.001), with the exceptions of corals and insects’ Beauty. Fishes, spreading out across several orders in our dataset, occupied almost the full range of the Beauty and Cuteness spectrum, skewed toward the lower half. Other invertebrates, which include arachnids and sea cucumbers, among others, were the lowest on both attributes (estimated mean Beauty 4.00 and Cuteness 3.53, *p* < 0.001).

**Figure 1.**
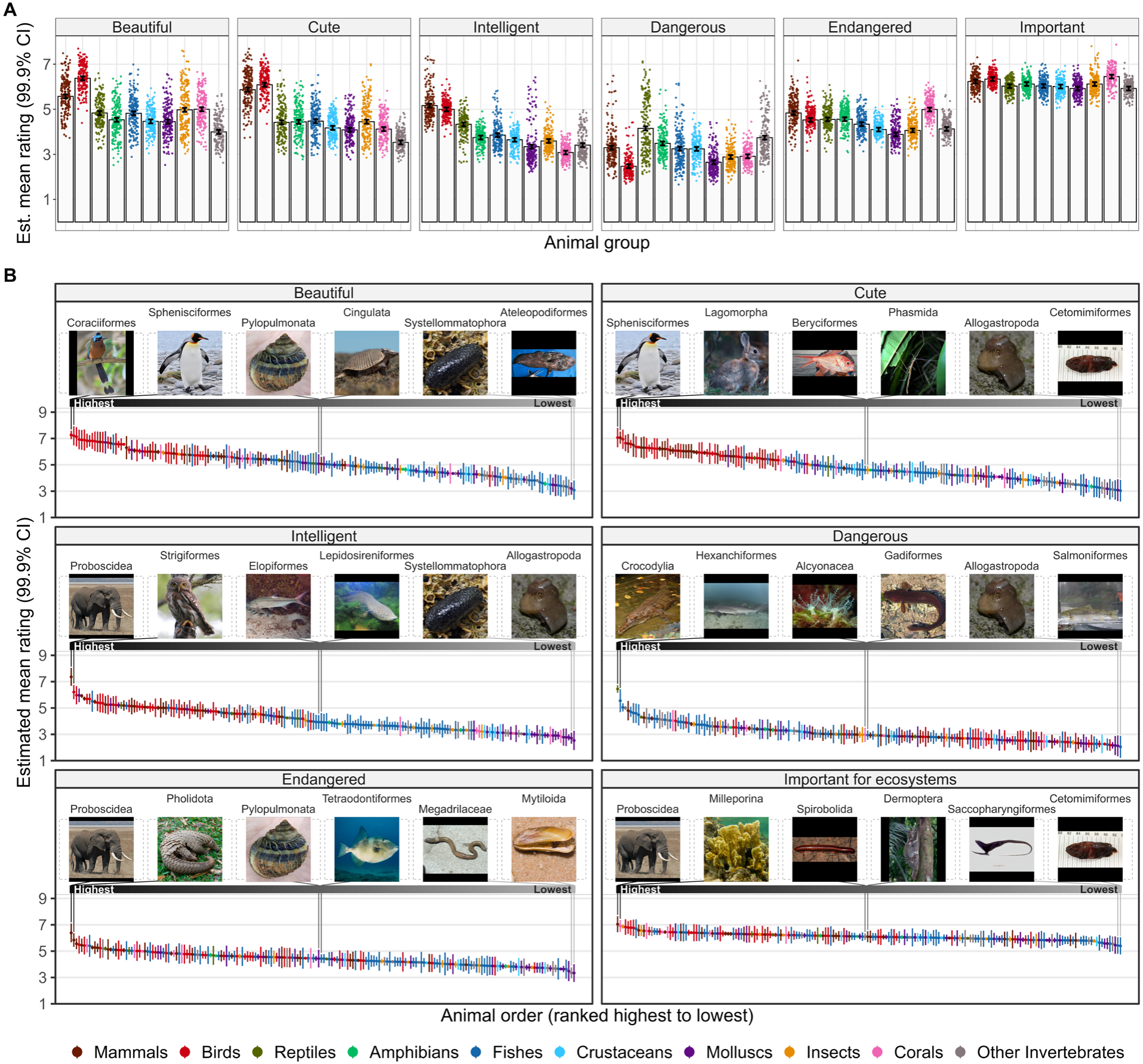
Overview of public perception of animals. Panel A shows the estimated mean ratings for each animal group and attribute. Each point (*n*_*s*_ = 1,973) denotes a species mean rating across all respondents who rated that species, and the bar height shows the estimated marginal means of the animal groups with 99.9% confidence interval. Panel B shows similar estimated mean ratings for the order level, with the points denoting estimates and vertical lines confidence intervals. All estimations were done using mixed-effect models with taxonomic grouping fixed effects and respondent random effects (more details in **Supplementary Materials**). Pairwise comparisons of the estimated marginal means employing Tukey’s adjustments for multiple comparisons revealed substantial differences in how respondents rated different animal groups across the six selected attributes (all pairwise comparisons, *p* < 0.001; 99.9% CI; **fig. S2**). Full data of the order-level estimates are provided in **Data S1**. Color represents the ten major animal groups. Order names and illustrative species images are provided for the orders with the highest, median, and lowest estimated mean ratings (all image credits provided in **Data S2)**. Since most orders have multiple species, the representing species image was chosen as the one with median average rating within the order.

Mammals were perceived as the most intelligent group (estimated mean Intelligence 5.16, *p* < 0.001), with birds, reptiles, fishes, amphibians, crustaceans, insects, molluscs, other invertebrates, and corals following in decreasing order. The top five highest rated orders on this attribute include Proboscidea (elephants), Strigiformes (owls), Falconiformes (falcons and caracaras), Sepiolida (bobtail squid), and Artiodactyla (even-toed ungulates and cetaceans).

Respondents generally recognized several other animal taxa shown to be intelligent (*11*), such as cephalopods (e.g., octopuses and squids), cartilaginous fishes (e.g., sharks and rays), and hymenopterans (e.g., bees and ants), with some perceived as rivaling mammals and birds (**Fig. 1** and **Data S1**). Among these attributes, the within-species variance was substantially lower in mammals and birds, indicating higher agreement in public ratings, while insects’ Beauty and Cuteness, and molluscs’ Intelligence showed the highest between-species variance, indicating that these groups contain species evaluated highly differently from another along these attributes (**fig. S1**).

Reptiles were perceived as significantly more dangerous than any other group, followed by other invertebrates (estimated mean Dangerousness 4.15 and 3.74, *p* < 0.001) (**Fig. 1** and **fig. S2**). Amphibians ranked third (estimated mean Dangerousness 3.49, *p* < 0.001), followed by mammals, fishes, and crustaceans. Taxa perceived as highly dangerous include crocodilians, snakes and lizards, arachnids, sharks and rays, carnivores, and large-bodied mammals. Most snakes except blindsnakes were perceived as highly dangerous regardless of actual venom: non-venomous and rear-fanged snakes (e.g., pythons, boas, and most colubrids) were rated only marginally less dangerous than venomous vipers and elapids (median Dangerousness 5.48 and 5.69, respectively). Eight of ten most dangerous-rated snakes were non-venomous, such as the burrowing red cylinder snake (*Cylindrophis ruffus*, mean Dangerousness 6.67) or the Madagascar tree boa (*Sanzinia madagascariensis*, mean Dangerousness 6.59).

Respondents broadly regarded all animal groups as important to the ecosystems (estimated means Ecological Importance between 5.92 and 6.45, all *p* < 0.001, interpreted as slightly important to important). Corals were perceived as the most ecologically important, followed by birds and mammals, while other invertebrates and molluscs were the least important. The animal group with the most variation in perceived ecological importance is insects, driven by the highly rated Hymenoptera (bees and ants), Diptera (flies and mosquitos), and Lepidoptera (butterflies and moths) versus the lower rated Orthoptera (grasshoppers and crickets) and Hemiptera (true bugs) (**fig. S1** and **Data S1**).

In terms of perceived conservation status, corals (estimated mean 4.99; Endangered) were rated on average as the most threatened group, higher than mammals, amphibians, and reptiles (estimated means 4.83, 4.56, and 4.55, respectively, all *p* < 0.001; Endangered). Molluscs were perceived as the least threatened (estimated mean 3.89; Vulnerable), substantially lower than all other groups (*p* < 0.001). Among 84 Critically Endangered species surveyed in WASP-A, only the black rhinoceros was perceived as Critically Endangered on average (mean 7.16). Other species perceived as highly threatened included several popular mammals and birds, such as western gorilla, Sunda pangolin, southern brown kiwi, or orca. Mammals had the highest between-species variances and lowest within-species variances in perceived conservation status (**fig. S1**), suggesting that respondents formed clearer, more uniform perception of mammals’ threatened status than any other groups.

### Public perception archetypes

To summarize the covariation among the six selected perception attributes, we performed a Principal Component Analysis (PCA) on species-level mean ratings (i.e., respondent-aggregated ratings of each species, n_s_ = 1,973). Three components explained 87.4% of the variance. PC1 (51.6%) captured strong correlations between aesthetic attributes (Beauty, Cuteness, and Intelligence, all loadings >0.77) and knowledge-based attributes (perceived Ecological Importance and Conservation Status, all loadings >0.67), while Dangerousness remained uncorrelated (loading -0.03). PC2 (21.9%) isolated perceived dangerousness (loading 0.96) as a separate dimension opposing aesthetic appeal. PC3 (13.9%) identified species perceived as ecologically important and threatened (0.62 and 0.41), but neither intelligence nor cute (-0.41 and -0.30). A PCA on individual ratings (n = 122,020) recovered three similar components explaining 77% of total variances (**fig. S3**). To identify perception archetypes, we clustered species on their six standardized mean ratings. The elbow method suggested four to six clusters, which we retained six as the largest number with meaningful, interpretable archetypes; solutions with more clusters only subdivided existing archetypes (see ‘**Materials and Methods**’).

The six archetypes were named ‘The Heroine’, ‘The Princess’, ‘The Villainess’, ‘The Average’, ‘The Steward’, and ‘The Wallflower’ (**Fig. 2**), due to their resemblance to character roles in storytelling. Because species-level perceptions form a continuum, these archetypes represent different regions of the perception spectrum rather than discrete perception types (**fig. S3**). Two robustness checks were implemented to assess the archetypes’ stability. We found that the archetypes were robust to both analytical choices and respondent resampling (**fig. S7** and **S8**; see **Materials and Methods**). Four archetypes re-emerged in 78-93% of 54 alternative clustering approaches and in 96-100% of 500 respondent bootstrap resamples (**fig. S7**). The Heroine was a smaller but distinctive archetype that separated from the Princess when more clusters were allowed (86% of alternative approaches with k ≥ 6) and was recovered in 91% of respondent resamples of the main analysis. Its lower separability likely reflects a smaller subset of appealing but more dangerous species, such as charismatic megafauna, that set it apart from the Princess.

**Figure 2.**
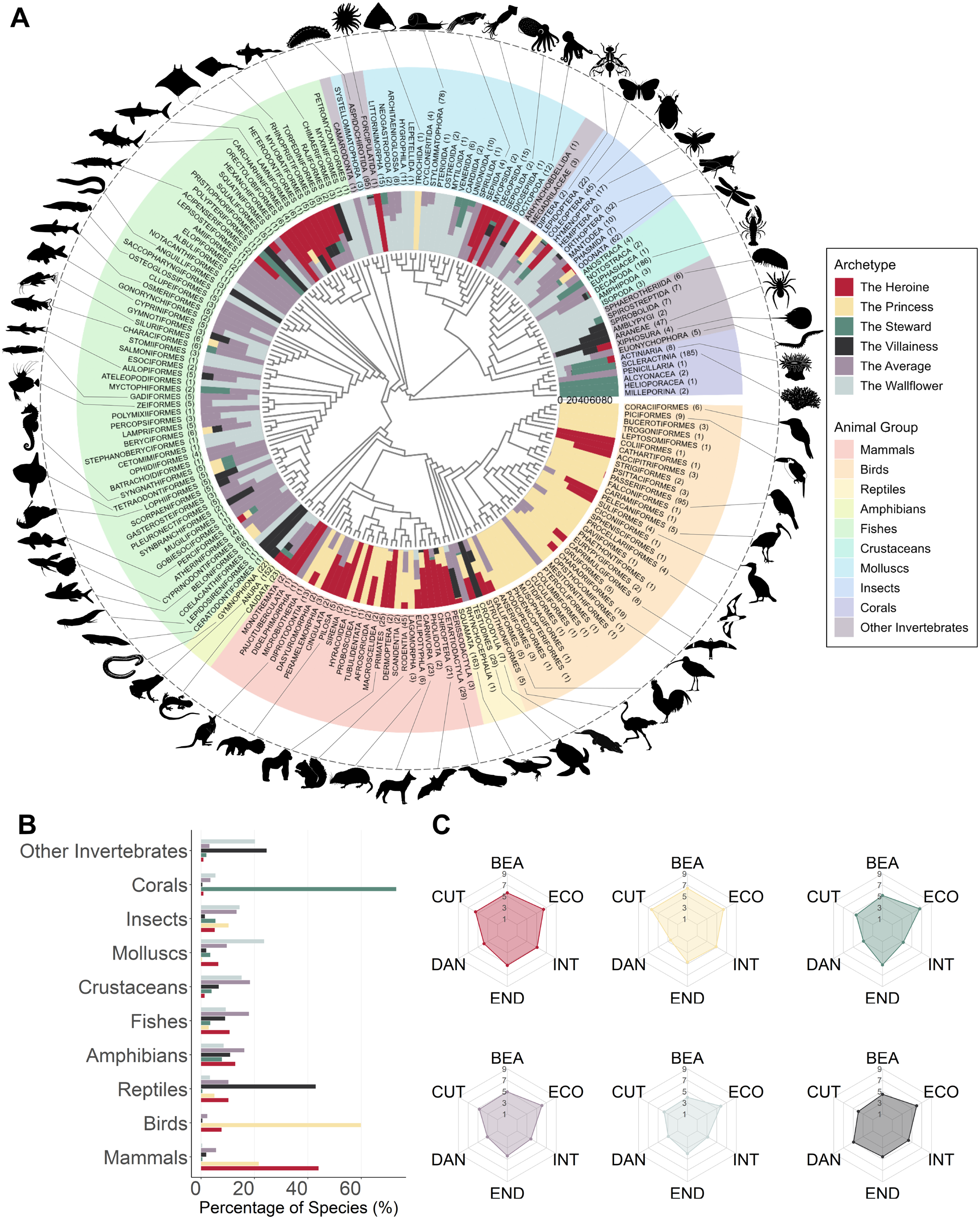
Public perception archetypes of 1,973 WASP-A species spread out across the animal kingdom. Panel A presents the six public perception archetypes mapped into the order-level taxonomic tree, with the inner ring colors representing the share of each archetype for each taxonomic order. Each tree tip represents one of the 192 animal orders together with the number of species sampled for that order in brackets. Species silhouettes show selected orders, prioritizing those with more species and/or having member species belonging to ‘Heroine’, ‘Princess’, and ‘Villainess’ archetypes. Because the number of species sampled in each order vary substantially across animal groups and only a few species were selected for most orders, the share of archetypes should only reflect the broader difference among animal groups rather than the distribution of perception archetypes within each order. Panel B presents the archetype membership for the ten animal groups, calculated as the percentage of the perception archetype the animal group occupies. The radar charts in Panel C shows the average rating value for each archetype along the six perceptual attributes: BEA – Beautiful, CUT – Cute, DAN – Dangerousness, END – Perceived Conservation Status, INT – Intelligence, ECO – Perceived Ecological Importance. Species silhouettes were retrieved from PhyloPic (https://www.phylopic.org/).

‘The Heroine’ archetype (*n*_*s*_ = 234, 11.9%) was characterized by species with high ratings across all dimensions, and the highest Intelligence (5.08) and perceived Conservation Status (5.23). Its members spanned over half of mammals (covering most sampled charismatic megafauna), half of sharks and rays, some large birds (e.g., shoebill or the California condor), alongside species from other animal groups. Interestingly, bats stayed on the neutral range of the aesthetic appeal (Beauty 4.80, Cuteness 4.90), but are perceived as highly intelligent (5.12) and important to ecosystems (6.41). Amphibian members included brightly coloured frogs (e.g., poison-dart frogs or tree frogs), salamanders, and newts. Reptile members included turtles and lizards. Top members were the gorilla, killer whale, black rhinoceros, gray wolf, and African elephant.

‘The Princess’ archetype (*n*_*s*_ = 282, 14.3%) showed the highest Beauty (6.43) and Cuteness (6.32) and the lowest Dangerousness (2.47), and was dominated by birds (*n*_*s*_ = 169) and mammals (*n*_*s*_ = 61). Unlike the Heroine archetype, Princess animals were defined by high appeal and the absence of perceived threat. Its most prototypical members were nearly every sampled bird from 33 of 36 orders (e.g., songbirds, woodpeckers, kingfishers, parrots, or owls) and small, fluffy mammals (e.g., red panda, sea otter, several rodents, marsupials, and primates). The Princess archetype also included several turtles, butterflies, and dragonflies. Only seven out of 153 bony fishes were part of this archetype, which comprises primarily of colorful marine and reef fishes (e.g., a seahorse, a flying fish, or a boxfish) and two freshwater fishes. Top members included the king penguin, bushtit (*Psaltriparus minimus*), red-crowned ant-tanager bird (*Habia rubica*), and the butterfly *Delias periboea*.

‘The Villainess’ archetype (*n*_*s*_ = 212, 10.7%) exhibited the highest Dangerousness (4.94) and below-neutral appeal (Beauty 4.51, Cuteness 3.97). It was dominated by few groups: reptiles (91 of 200 species, including most snakes and all crocodilians), most spiders (45 of 47 species), several amphibians, fishes (e.g., chimaeras, anglerfishes, and lungfishes), large decapod crustaceans (e.g., crayfishes, lobsters, and freshwater crabs), and few other invertebrates (e.g., horseshoe crabs, velvet worms, millipedes). Only one bird (the common ostrich) and four mammals were included in this archetype (the spotted hyena, wild boar, and two peccaries). Top ‘Villainess’ members included the Nile crocodile, false gharial, Chocoan toad-headed pitviper (*Bothrocophias myersi*), Chinese alligator, and red cylinder snake (*Cylindrophis ruffus*).

‘The Average’ archetype (*n*_*s*_ = 519, 26.3%) was the most common archetype, defined by average perceptions on all aesthetic attributes (Beauty 4.94, Cuteness 4.71, Dangerousness 3.07, Intelligence 3.81). It was the most taxonomically balanced archetype, drawing members from all ten animal groups, with crustaceans (18%), fishes (18%), amphibians (16%), and insects (13%) as the largest contributors. Example members included the Northern hairy-nosed wombat (*Lasiorhinus krefftii*), brown pelican (*Pelecanus occidentalis*), Vietnamese giant snail (*Bertia cambojiensis*), the arapaima (*Arapaima gigas*), or the freshwater crab *Poppiana dentata*.

‘The Steward’ (ns = 205, 10.4%) describes species perceived as the most ecologically important (6.60) and highly threatened (5.13), but are neither intelligent (3.27) nor cute (4.39), consistent to PC3. This archetype was dominated by corals, including three-quarters of all coral species (150 of 199), most of them stony corals (140). Other members included sea cucumbers, the smooth giant clam (*Tridacna derasa*), freshwater mussels, wild bees, damselflies, lobsters, and several frogs and salamanders. Top members included the corals *Pocillopora meandrina, Echinopora horrida, Madracis kirbyi*, the pillar coral (*Dendrogyra cylindrus*), and *Agaricia humilis*.

‘The Wallflower’ archetype (*n*_*s*_ = 521, 26.4%) was the lowest-rated group overall: Beauty (3.95), Cuteness (3.75), Dangerousness (2.92), Intelligence (3.14), perceived Conservation Status (3.98), and Ecological Importance (5.82). It contained the majority of molluscs (123 of 200 species) and other invertebrates (105 of 179 species), and over a third of crustaceans and insects, but no birds and only two mammals, the Pyrenean desman (*Galemys pyrenaicus*) and the lesser bamboo rat (*Cannomys badius*). Species belonging to this archetype tend to possess two morphological patterns. First, having limbless, fossorial, or soft-bodied forms, such as sea cucumbers, land snails, earthworms, caecilians, blind snakes, worm lizards, or blind skinks. Second, small, drab, or cryptic members of otherwise better-regarded groups, including freshwater decapods, beetles, grasshoppers, moths, corals, and some deep-sea fishes (e.g., hatchetfishes, dragonfishes, and dories). Notably, many of these species were represented by images with lower resolution, dead specimens, or unnatural colorations, such as several aquatic snails and deep-sea fishes (e.g., the barreleye *Winteria telescopa* or silver spinyfin *Diretmus argenteus*), since these images were the best available of the taxa (*12*). The lowest-rated members included land slugs *Filicaulis seychellensis, Drusia valenciennii, Testacella scutulum*, and *Ambigolimax nyctelius*, and an isopod *Thermosphaeroma smithi*.

## Drivers of perceived ecological value and conservation status

### Public perception is mismatched with actual conservation status

Excluding Data Deficient species (10,620 responses of 173 species), perceived conservation status was essentially uncorrelated with IUCN Red List status (n = 111,400 responses of 1,800 species; Spearman ρ = 0.04, *p <0*.*001*) and threat was systematically overestimated (mean perception error = 1.63) (Panels A and B, **Fig. 3**). Nearly all respondents (95.2%) considered at least one species to be threatened (i.e., rated three or higher), despite the majority of species evaluated in the IUCN Red List belonging to the Least Concern category. Respondents perceived the species to be threatened in 76.7% of the cases (n = 85,426), of which, 15.4% of the responses (n = 17,105) were between 7 and 8 – Critically Endangered, and 6.1% (n = 6,759) rated 9 – Extinct in the wild. Perception mismatch occurred consistently but unequally across animal groups (Panel C, **Fig. 3**). On average, the public overperceived the conservation status of Least Concern and Near Threatened mammals, birds, reptiles, amphibians, and corals by a larger margin than that of the other animal groups. In contrast, they also underperceived Endangered and Critically Endangered crustaceans, molluscs, insects, and other invertebrates more strongly than that of any other animal groups.

**Figure 3.**
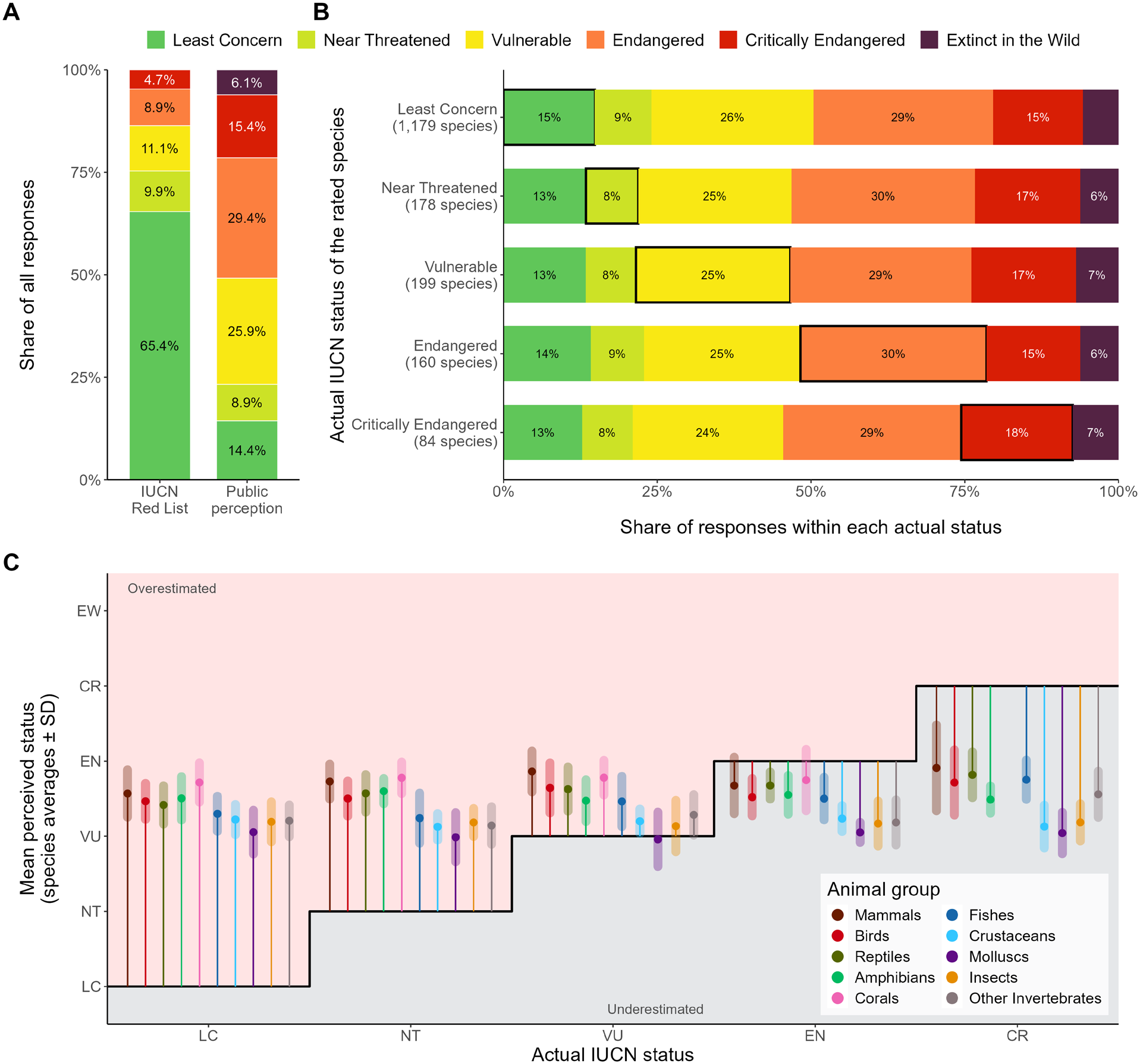
Mismatch in perceived and actual conservation status by animal group. Panel A shows the share of all responses by the IUCN Red List status of the rated species and by the status perceived by respondents (excluding Data Deficient species; n = 111,400). Panel B shows the perceived status within each actual IUCN status. Outlined segments indicate a match between perceived and actual status. The numbers in brackets give the number of species per status (excluding Data Deficient species; n_s_ = 1,800 species). Panel C is a lolipop chart showing the differences between the mean perceived status (y-axis) and actual status (x-axis). Each dot represents the group-mean perceived status, calculated from species averages, with shaded bars showing ±1 SD across species. The thin lines connect the actual status (black line) to the mean perceived status (colored dots), showing the magnitude and direction of the difference; area above the black line indicates overestimation (in pink) and below the black line indicate underestimation (in gray). The mapping of rating values to perceived categories is described in ‘**Materials and Methods**’. Critically Endangered corals are absent from Panel C because no species met this criterion in our sample.

### Species aesthetics track perceptions of species values and threats

Given that the public incorrectly estimates actual conservation status and systematic differences in their judgements exist among animal groups, we further tested how strongly species appeal correlates with perceived Conservation Status and perceived Ecological Importance. For each outcome variable, we considered three different effect structures for species and respondent: (i) a conservative two-way fixed-effects model, (ii) a mixed-effects model with species fixed effect and respondent random effect, and (iii) a two-way random-effects model with Mundlak decomposition breaking each explanatory attributes into a between-composition (i.e., species mean rating across respondents) and a within-composition (i.e., deviation of the respondent’s rating from the species mean) (*13*). All models consistently showed that higher Beauty, Cuteness, and Intelligence ratings jointly predicted higher perceived Ecological Importance and Conservation Status (**Fig. 4, table S1**). The Mundlak between-species composition further showed that this pattern is also observed across species for Beauty: more beautiful species are also perceived as more threatened and more ecologically important, on average. This pattern replicates for Intelligence, but not fully for Cuteness and Dangerousness (**Fig. 4**).

**Figure 4.**
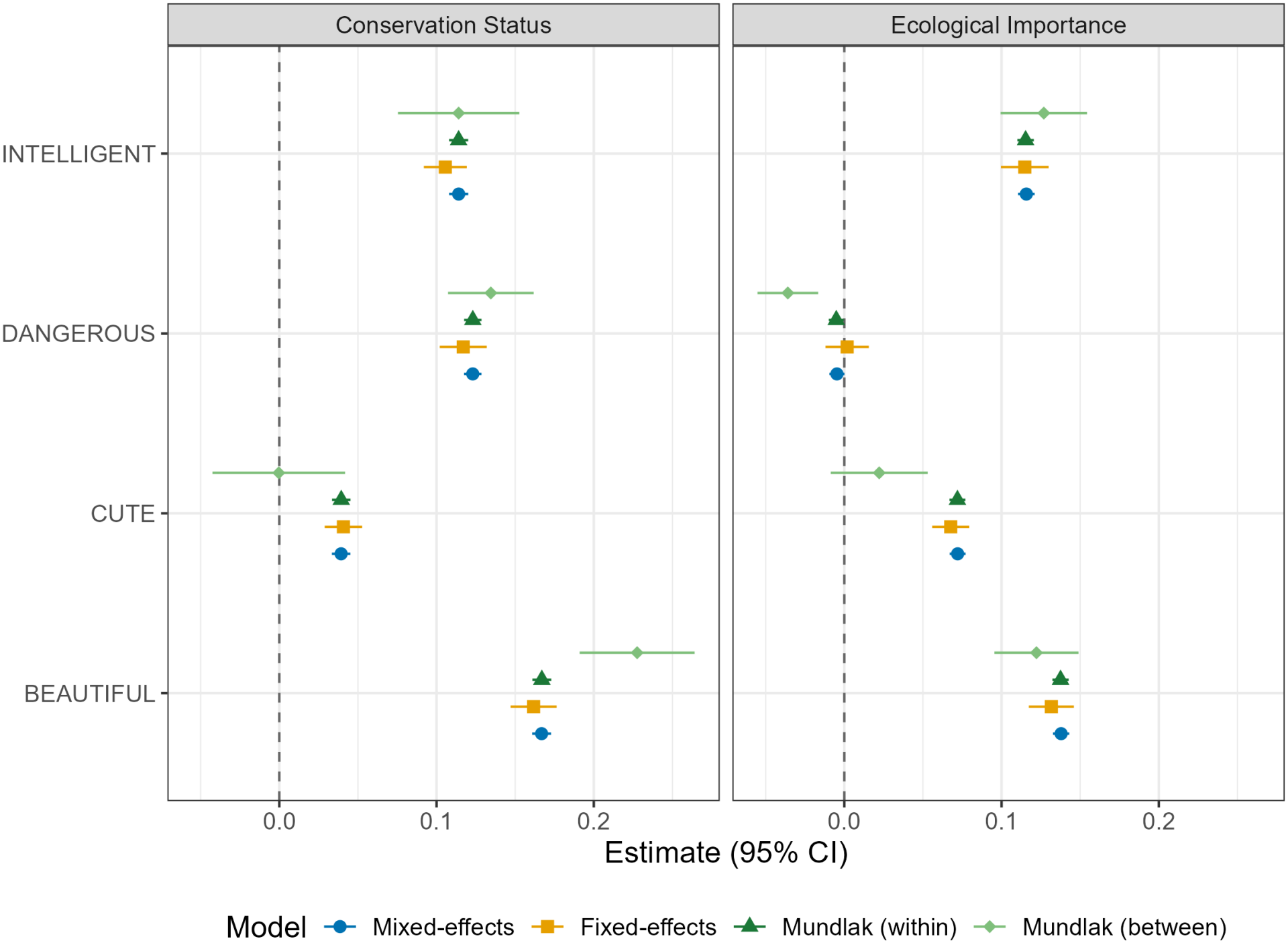
Aesthetic predictors of perceived ecological importance and conservation status. Coefficient estimates (95% CI) show the expected effect of increasing one point in Beauty, Cuteness, Intelligence, and Dangerousness, on perceived Conservation Status (left panel) and perceived Ecological Importance (right panel). Three models are compared: (i) a two-way fixed-effects model (FE, in gray), (ii) a mixed-effects model with species fixed effects and respondent random intercepts (Mixed-effects, in orange), and (iii) a two-way random-effects model with Mundlak decomposition (shown as Mundlak within and Mundlak between components, in blue and teal, respectively). The table version of this figure is reported in **table S1**.

Overall, the Mundlak within-species composition suggested that if a respondent rated a species three points higher in each of Beauty, Cuteness, and Intelligence, they would also rate it 0.98- and 0.96-point higher in perceived Ecological Importance and Conservation Status, respectively. For an average species, this increase amounts to, e.g., the difference between neither harmful nor important and slightly important, or between vulnerable and endangered.

## Avenues for conservation promotion in support of global biodiversity goals

Based on a comprehensive analysis of a unique, taxonomic-rich dataset containing public perception of species spanning the animal kingdom, we showed that public perception of animals forms highly diverse perceptual spectra, and can be represented by six main perceptual archetypes. We also showed that respondents do not accurately track species’ actual threatened status, but on average consider all species to be threatened, likely owing to broad societal awareness on biodiversity issues (*14*). Furthermore, corals, mammals, amphibians, and reptiles were the four groups perceived as the most threatened, indicating that respondents are aware of ongoing global declines threatening these groups (*15*–*17*). Despite the overestimation of species threat, we also found that genuinely threatened species are underestimated, and this underestimation is stronger among less appealing groups. Our regression analysis confirmed that perceptions of species appearance (i.e., Beauty, Cuteness, and Intelligence) were significantly positively associated with both perceived Conservation Status and Ecological Importance, plausibly suggesting that the public may use species appearance as cues when inferring their ecological values and threats. Overall, these findings show that less attractive taxa, such as fishes, reptiles, amphibians, molluscs, insects, and other invertebrates, are often perceived as less threatened and less important for the ecosystems despite their actual ecological values and threats. This can contribute a further explanation to the mechanism underlying the current taxonomically biased landscape of conservation funding (*1*).

The current species promotion model focusing on charismatic mammals and birds perpetuates taxonomic bias and is likely insufficient to promote public awareness and support for biodiversity as a whole. Our analysis, grounded on a kingdom-wide assessment of public perceptions of animals (*12*) indicates that, although charismatic species are more frequently noticed in mammals and birds, potential charismatic species may be present throughout the animal kingdom. The perception archetypes identified in our study are useful to characterize broad regions of public perceptions of animals and locate the taxonomic branches likely to contain charismatic species. They also provide empirical evidence to support the multi-dimensionality of species charisma as a combination of diverse types of public perceptions, consistent with the theory of Non-human Charisma (*18*). For instance, the ‘Heroine’ archetype broadly represents the large and majestic species, which includes many popular charismatic megafauna like the orca or African elephants, whereas the ‘Princess’ archetype broadly represents species perceived as highly cute and beautiful, but not dangerous, like the charismatic koala, green turtle, or the spiny seahorse (*Hippocampus histrix*).

Our study has several important caveats. First, our data is skewed toward European respondents (**fig. S6**) and, owing to opportunistic sampling, likely lean toward more curious or nature-connected public segment. This could lead to respondents rating species more favourably overall or perceive certain groups less negatively (*19*), which can cause our group-wise comparisons to underestimate the differences but unlikely affect their direction. Second, our results are correlational and cannot establish whether species appeal drives knowledge-based judgements, or vice versa, or whether a latent factor drives both. Nevertheless, given that conservation communications expose the public to only a small, recurring set of charismatic species (*3, 20*), prior knowledge is unlikely to have a considerable impact on perceived appeal of most species in our sample.

Finally, despite being the largest database of its kind to date, WASP-A currently covers only a modest fraction of the mega-diverse animal kingdom (1,973 species versus millions; see e.g., (*21*)). While WASP-A is particularly useful for comparisons across animal groups, other large-scale, taxa-focused datasets, such as (*8*–*10*) can provide more detailed gradient of public perceptions within the focused taxa. Similarly, although our six attributes widely considered to shape species charisma (*19, 22*–*24*), they do not capture all of its’ potential factors (*18*). Collective efforts to harmonize these databases are thus crucial for a detailed picture of public perceptions of the whole animal kingdom. Future research implementing physiological experiments (e.g., eye-tracking, heart rate, or brain signals (*25*–*27*)) or integrating WASP-A data with other visual, biological, or psychological dimensions (e.g., image analysis, species morphological traits, or nature connectedness (*18, 28*)) can improve our understanding of what makes a species charismatic and how such a human-species connection manifest.

Acknowledging that our decisions are biased to what we see is only the first step to guide meaningful action to protect biodiversity. To halt and reverse biodiversity loss, it is urgent to realign public attention and support, conservation actions and fundings, and research efforts toward the bulk of biodiversity. Our results offer practical guidance for conservation stakeholders toward this direction. For fundraising and communication efforts, the archetypes provide an empirical basis to identify overlooked species with flagship potential (i.e., Cinderella species (*20*)) and misperceptions (e.g., irrational fear of non-venomous snakes and spiders) which can lead to aversion or lack of support for nature (*29*). Given that perceptions can also vary considerably between respondents for the same species (**fig. S1**), these efforts can further be tailored to different audiences. For policy, perceptions of species appearance can be included as a correction factor to mitigate existing taxonomic bias in institutional species prioritization and compensatory programs, such as the EU’s Habitats Directive and the LIFE Programme, or the US’ Endangered Species Act (*2, 30, 31*). For practitioners, this information can inform an early identification of potentially illegally traded animals (*32*) or invasive species (*33*), especially for groups like invertebrates where trade or presence data is currently rare. Practitioners can also include perception data alongside a broader set of outcomes to test the effectiveness of interventions on shifting public perception and inspiring behavior change.

## References only cited in the Supplementary Materials

(*35, 36*), (*37*), (*38*), (*39*), (*40*), (*41*), (*42*), (*43*), (*44*), (*45, 46*)

## Acknowledgments

AI-assisted technologies including Claude AI and Grammarly were used to assist the authors in writing codes and improving the readability of this manuscript. The authors take full responsibility for the legitimacy and accuracy of all content provided. We sincerely thank the following individuals and institutions who have kindly provided support for our data collection: Professor dr. Claver Sibomana, Munib Khanyari, Pravar Mourya, Noopur Borawake, Muhammad Uzair, Mohammad Abdus Shakur, Arun Prasanth, Rintu Manda, CEBioS Programme at the Royal Belgian Institute of Natural Sciences, Pairi Daiza, Dublin Zoo, Prague Zoo, Loro Parque, Copenhagen Zoo, Perth Zoo, Tiergarten Straubing, Africam Safari, Lille Zoo, Zoo Marine Portugal, Fundación Temaikèn, and University of Limpopo. Part of this research was conducted during two research visits of TN to the Wildlife Conservation Research Unit (WildCRU) and the Environmental Change Institute (ECI), University of Oxford in October 2024 and April 2026.

## Funding

Research Foundation – Flanders (FWO) Junior Postdoctoral Fellowship 12AIZ26N (TN) Research Foundation – Flanders (FWO) Grant for a long stay abroad V456324N (TN)

Research Foundation – Flanders (FWO) Grant for a long stay abroad V426626N (TN)

Hasselt University’s Special Research Fund BOF21OWB09 (TN)

DSTI-NRF SARChI Chair 101054 (WL)

## Author contributions

Tuan Nguyen (TN), Maarten P. M. Vanhove (MV), Diogo Veríssimo (DV), Luc Janssens de Bisthoven (LB), Emmanuel Abwe (EA), Maxwell Barson (MB), Hocein Bazairi (HB), Özgün Emre Can (OC), Pradeep Kumar Dubey (PKD), Enoutchy Fabrice Bouah (EFB), Wilmien Luus-Powell (WL), Kawtar Machhour (KM), Pascal MulungulaMasilya (PM), Cosmas Munga (CM), German Augusto Murrieta Morey (GM), Ed Netherlands (EN), Linh Ha Nguyen (LN), Albert Otieno Owino (AO), Sean Pang (SP), Rodrigue Pèlèbè (RP), Fortunate M. Phaka (FP), Cong Anh Phan (CP), Miguel Rubio-Godoy (MR), Vijayan Jithin (VJ), Tamuka Nhiwatiwa (TNh), Robert Malina (RM).

Conceptualization: TN, MV, DV, RM

Data curation: TN

Formal analysis: TN, DV

Funding acquisition: TN, MV, RM

Investigation: TN, MV, EA, MB, HB, OC, PKD, EFB, WL, KM, PM, CM, GM, EN, LN, AO, SP, RP, FP, CP, MR, VJ, TNh

Methodology: TN, MV, RM

Project administration: TN, MV, RM

Resources: MV, RM

Software: TN Supervision: MV, RM

Validation: TN

Visualization: TN

Writing – original draft: TN, DV, LJ, MV, RM

Writing – review & editing: MV, DV, LJ, EA, MB, HB, OC, PKD, FBE, WL, KM, PM, CM, GM, EN, LN, AO, SP, RP, FP, CP, MR, VJ, RM, TNh

## Diversity, equity, ethics, and inclusion

This study was carried out by an international team that includes researchers from several countries across Africa, Asia, Latin America, and Europe who took part in local data collection and the prepration of this manuscript.

## Data, code, and materials availability

All data, code, and materials used in the analysis are available on Zenodo (*34*).

## References and Notes

1. B. Guénard, A. C. Hughes, C. Lainé, S. Cannicci, B. D. Russell, G. A. Williams, Limited and biased global conservation funding means most threatened species remain unsupported. Proc. Natl. Acad. Sci. 122, e2412479122 (2025).

2. A. Francx, S. Rousseau, Hidden patterns in fauna compensation values in European biodiversity legislation. Nat. Ecol. Evol., 1–9 (2026).

3. T. Nguyen, M. P. M. Vanhove, S. Bruns, R. Malina, The hidden majority: Zoos can simultaneously engage public interest and curb taxonomic bias on social media communication. Biol. Conserv. 311, 111416 (2025).

4. J. Troudet, P. Grandcolas, A. Blin, R. Vignes-Lebbe, F. Legendre, Taxonomic bias in biodiversity data and societal preferences. Sci. Rep. 7, 9132 (2017).

5. I. R. Caldwell, J.-P. A. Hobbs, B. W. Bowen, P. F. Cowman, J. D. DiBattista, J. L. Whitney, P. A. Ahti, R. Belderok, S. Canfield, R. R. Coleman, M. Iacchei, E. C. Johnston, I. Knapp, E. M. Nalley, T. M. Staeudle, Á. J. Láruson, Global trends and biases in biodiversity conservation research. Cell Rep. Sustain. 1, 100082 (2024).

6. S. Mammola, D. Fontaneto, A. Bellvert, M. Chialva, M. Adamo, The biodiversity we ignore: A global meta-analysis on taxonomic bias. Ambio, doi: 10.1007/s13280-026-02479-8 (2026).

7. S. Mammola, M. Adamo, D. Antić, J. Calevo, T. Cancellario, P. Cardoso, D. Chamberlain, M. Chialva, F. Durucan, D. Fontaneto, D. Goncalves, A. Martínez, L. Santini, I. Rubio-Lopez, R. Sousa, D. Villegas-Rios, A. Verdes, R. A. Correia, Drivers of species knowledge across the tree of life. eLife 12, RP88251 (2023).

8. J. Langlois, F. Guilhaumon, F. Baletaud, N. Casajus, C. D. A. Braga, V. Fleuré, M. Kulbicki, N. Loiseau, D. Mouillot, J. P. Renoult, A. Stahl, R. D. S. Smith, A.-S. Tribot, N. Mouquet, The aesthetic value of reef fishes is globally mismatched to their conservation priorities. PLOS Biol. 20, e3001640 (2022).

9. A. Haukka, A. Lehikoinen, S. Mammola, W. Morris, A. Santangeli, The iratebirds Citizen Science Project: a Dataset on Birds’ Visual Aesthetic Attractiveness to Humans. Sci. Data 10, 297 (2023).

10. L. Dapporto, N. Mouquet, C. Bruschini, S. Arif, S. Bonelli, A. Bordoni, F. Cappa, G. Chelazzi, R. Ffrench-Constant, M. Giannoni, M. Joron, S. Kamenova, E. Keskin, E. Kühn, D. J. Lohman, K. Lucek, E. Marabuto, M. Menchetti, T. C. Moreira-Pinhal, G. Moro, G. Orizaola, L. Pasquali, M. S. Volponi, V. Salvati, C. G. Sevilleja, C. van Swaay, M. Warren, I. Wynhoff, R. Vila, M. Wiorek, L. Mingrui, C. J. Wright, V. Zingaro, A. S. Bartoňová, A. Cini, M. Portera, Beauty bias in butterfly research and conservation. Curr. Biol. 0 (2026).

11. J. Birch, A. K. Schnell, N. S. Clayton, Dimensions of Animal Consciousness. Trends Cogn. Sci. 24, 789–801 (2020).

12. T. Nguyen, R. Malina, I. Mokas, A. Papakonstantinou, O. Polyzos, M. P. M. Vanhove, WASP: the World Archives of Species Perception. Database 2023, baad003 (2023).

13. Y. Mundlak, On the Pooling of Time Series and Cross Section Data. Econometrica 46, 69–85 (1978).

14. G. H. de Oliveira Caetano, R. Vardi, I. Jarić, R. A. Correia, U. Roll, D. Veríssimo, Evaluating global interest in biodiversity and conservation. Conserv. Biol. 37, e14100 (2023).

15. J. A. Luedtke, J. Chanson, K. Neam, L. Hobin, A. O. Maciel, A. Catenazzi, A. Borzée, A. Hamidy, A. Aowphol, A. Jean, Á. Sosa-Bartuano, A. Fong G., A. de Silva, A. Fouquet, A. Angulo, A. A. Kidov, A. Muñoz Saravia, A. C. Diesmos, A. Tominaga, B. Shrestha, B. Gratwicke, B. Tjaturadi, C. C. Martínez Rivera, C. R. Vásquez Almazán, C. Señaris, S. R. Chandramouli, C. Strüssmann, C. F. Cortez Fernández, C. Azat, C. J. Hoskin, C. Hilton-Taylor, D. L. Whyte, D. J. Gower, D. H. Olson, D. F. Cisneros-Heredia, D. J. Santana, E. Nagombi, E. Najafi-Majd, E. S. H. Quah, F. Bolaños, F. Xie, F. Brusquetti, F. S. Álvarez, F. Andreone, F. Glaw, F. E. Castañeda, F. Kraus, G. Parra-Olea, G. Chaves, G. F. Medina-Rangel, G. González-Durán, H. M. Ortega-Andrade, I. F. Machado, I. Das, I. R. Dias, J. N. Urbina-Cardona, J. Crnobrnja-Isailović, J.-H. Yang, J. Jianping, J. T. Wangyal, J. J. L. Rowley, J. Measey, K. Vasudevan, K. O. Chan, K. V. Gururaja, K. Ovaska, L. C. Warr, L. Canseco-Márquez, L. F. Toledo, L. M. Díaz, M. M. H. Khan, M. Meegaskumbura, M. E. Acevedo, M. F. Napoli, M. A. Ponce, M. Vaira, M. Lampo, M. H. Yánez-Muñoz, M. D. Scherz, M.-O. Rödel, M. Matsui, M. Fildor, M. D. Kusrini, M. F. Ahmed, M. Rais, N. G. Kouamé, N. García, N. L. Gonwouo, P. A. Burrowes, P. Y. Imbun, P. Wagner, P. J. R. Kok, R. L. Joglar, R. J. Auguste, R. A. Brandão, R. Ibáñez, R. von May, S. B. Hedges, S. D. Biju, S. R. Ganesh, S. Wren, S. Das, S. V. Flechas, S. L. Ashpole, S. J. Robleto-Hernández, S. P. Loader, S. J. Incháustegui, S. Garg, S. Phimmachak, S. J. Richards, T. Slimani, T. Osborne-Naikatini, T. P. F. Abreu-Jardim, T. H. Condez, T. R. De Carvalho, T. P. Cutajar, T. W. Pierson, T. Q. Nguyen, U. Kaya, Z. Yuan, B. Long, P. Langhammer, S. N. Stuart, Ongoing declines for the world’s amphibians in the face of emerging threats. Nature 622, 308–314 (2023).

16. N. Cox, B. E. Young, P. Bowles, M. Fernandez, J. Marin, G. Rapacciuolo, M. Böhm, T. M. Brooks, S. B. Hedges, C. Hilton-Taylor, M. Hoffmann, R. K. B. Jenkins, M. F. Tognelli, G. J. Alexander, A. Allison, N. B. Ananjeva, M. Auliya, L. J. Avila, D. G. Chapple, D. F. Cisneros-Heredia, H. G. Cogger, G. R. Colli, A. de Silva, C. C. Eisemberg, J. Els, A. Fong G., T. D. Grant, R. A. Hitchmough, D. T. Iskandar, N. Kidera, M. Martins, S. Meiri, N. J. Mitchell, S. Molur, C. de C. Nogueira, J. C. Ortiz, J. Penner, A. G. J. Rhodin, G. A. Rivas, M.-O. Rödel, U. Roll, K. L. Sanders, G. Santos-Barrera, G. M. Shea, S. Spawls, B. L. Stuart, K. A. Tolley, J.-F. Trape, M. A. Vidal, P. Wagner, B. P. Wallace, Y. Xie, A global reptile assessment highlights shared conservation needs of tetrapods. Nature 605, 285–290 (2022).

17. M. González-Rivero, T. Dallison, J. Wicquart, A. Brigdale, M. Logan, E. K. Fobert, F. Staub, S. Planes, “Status of Coral Reefs of the World: 2025” (Global Coral Reef Monitoring Network (GCRMN) and International Coral Reef Initiative (ICRI), 2026); 10.59387/LFPR6347.

18. J. Lorimer, Nonhuman Charisma. Environ. Plan. Soc. Space 25, 911–932 (2007).

19. M. Soga, M. J. Evans, Biophobia: What it is, how it works and why it matters. People Nat. 6, 922–931 (2024).

20. R. J. Smith, D. Veríssimo, N. J. B. Isaac, K. E. Jones, Identifying Cinderella species: uncovering mammals with conservation flagship appeal. Conserv. Lett. 5, 205–212 (2012).

21. R. K. Colwell, L. M. Guzman, D. Steinke, A. Chao, D. H. Janzen, W. Hallwachs, A. Baker, J. L. Fernández-Triana, P. D. N. Hebert, F. Joyce, R. Puschendorf, D. L. J. Quicke, R. Rougerie, M. A. Smith, N. Zamora, M. J. Sharkey, Constructing a lower-bound estimate of the global number of insect species on a hyperdiverse empirical foundation. Proc. Natl. Acad. Sci. 123, e2524283123 (2026).

22. C. Albert, G. M. Luque, F. Courchamp, The twenty most charismatic species. PLOS ONE 13, e0199149 (2018).

23. N. M. Castillo-Huitrón, E. J. Naranjo, D. Santos-Fita, E. Estrada-Lugo, The Importance of Human Emotions for Wildlife Conservation. Front. Psychol. 11 (2020).

24. A. J. Knight, “Bats, snakes and spiders, Oh my!” How aesthetic and negativistic attitudes, and other concepts predict support for species protection. J. Environ. Psychol. 28, 94–103 (2008).

25. F. Mormann, J. Dubois, S. Kornblith, M. Milosavljevic, M. Cerf, M. Ison, N. Tsuchiya, A. Kraskov, R. Q. Quiroga, R. Adolphs, I. Fried, C. Koch, A category-specific response to animals in the right human amygdala. Nat. Neurosci. 14, 1247–1249 (2011).

26. M. Borgi, I. Cogliati-Dezza, V. Brelsford, K. Meints, F. Cirulli, Baby schema in human and animal faces induces cuteness perception and gaze allocation in children. Front. Psychol. 5 (2014).

27. E. Landová, Š. Peléšková, K. Sedláčková, M. Janovcová, J. Polák, S. Rádlová, B. Vobrubová, D. Frynta, Venomous snakes elicit stronger fear than nonvenomous ones: Psychophysiological response to snake images. PLOS ONE 15, e0236999 (2020).

28. F. Ducarme, G. Luque, F. Courchamp, What are “charismatic species” for conservation biologists ? Biosci. Master Rev. 1, 1–8 (2013).

29. S. Mammola, V. Nanni, S. Martino, R. Correia, E. M. Eckert, M. M. Norberg, M. Soga, Beyond mental well-being: A One Health perspective on biophobias. BioScience, biaf084 (2025).

30. S. Mammola, N. Riccardi, V. Prié, R. Correia, P. Cardoso, M. Lopes-Lima, R. Sousa, Towards a taxonomically unbiased European Union biodiversity strategy for 2030. Proc. R. Soc. B Biol. Sci. 287, 20202166 (2020).

31. W. Walsh, L. L. Figueroa, Data deficiency, taxonomic bias, and economic interests curtail insect and arachnid conservation in the United States. Proc. Natl. Acad. Sci. 123, e2522779123 (2026).

32. B. R. Scheffers, B. F. Oliveira, I. Lamb, D. P. Edwards, Global wildlife trade across the tree of life. Science 366, 71–76 (2019).

33. I. Jarić, F. Courchamp, R. A. Correia, S. L. Crowley, F. Essl, A. Fischer, P. González-Moreno, G. Kalinkat, X. Lambin, B. Lenzner, Y. Meinard, A. Mill, C. Musseau, A. Novoa, J. Pergl, P. Pyšek, K. Pyšková, P. Robertson, M. von Schmalensee, R. T. Shackleton, R. A. Stefansson, K. Štajerová, D. Veríssimo, J. M. Jeschke, The role of species charisma in biological invasions. Front. Ecol. Environ. 18, 345–353 (2020).

34. T. Nguyen, R. Malina, D. Veríssimo, M. Vanhove, WASP-A: The World Archives of Species Perception - Animals (2026). 10.5281/zenodo.24947644.

35. S. T. Garnett, G. B. Ainsworth, K. K. Zander, Are we choosing the right flagships? The bird species and traits Australians find most attractive. PLOS ONE 13, e0199253 (2018).

36. E. A. Macdonald, D. Burnham, A. E. Hinks, A. J. Dickman, Y. Malhi, D. W. Macdonald, Conservation inequality and the charismatic cat: Felis felicis. Glob. Ecol. Conserv. 3, 851–866 (2015).

37. IPBES, “Methodological assessment of the diverse values and valuation of nature of the Intergovernmental Science-Policy Platform on Biodiversity and Ecosystem Services” (Zenodo, 2022); 10.5281/zenodo.7687931.

38. IUCN, The IUCN Red List of Threatened Species, version 2024-2 (2024); https://www.iucnredlist.org.

39. OpenTreeOfLife, B. Redelings, L. L. S. Reyes, K. A. Cranston, J. Allman, M. T. Holder, E. J. McTavish, Open Tree of Life Synthetic Tree (2019). 10.5281/zenodo.3937741.

40. F. Michonneau, J. W. Brown, D. J. Winter, rotl: an R package to interact with the Open Tree of Life data. Methods Ecol. Evol. 7, 1476–1481 (2016).

41. L. Kaufman, P. J. Rousseeuw, “Partitioning Around Medoids (Program PAM)” in Finding Groups in Data: An Introduction to Cluster Analysis (John Wiley & Sons, Hoboken, NJ, 1990), pp. 68–125.

42. M. Maechler, P. Rousseeuw, A. Struyf, M. Hubert, K. Hornik, Cluster: Cluster Analysis Basics and Extensions (2025; https://CRAN.R-project.org/package=cluster).

43. L. Scrucca, M. Fop, T. B. Murphy, A. E. Raftery, mclust 5: Clustering, Classification and Density Estimation Using Gaussian Finite Mixture Models. R J. 8, 289–317 (2016).

44. A. Bell, K. Jones, Explaining Fixed Effects: Random Effects Modeling of Time-Series Cross-Sectional and Panel Data. Polit. Sci. Res. Methods 3, 133–153 (2015).

45. E. Pebesma, R. Bivand, Spatial Data Science: With Applications in R (Chapman and Hall/CRC, 2023; https://r-spatial.org/book/).

46. R Core Team, R: A Language and Environment for Statistical Computing (R Foundation for Statistical Computing, Vienna, Austria, 2024; https://www.R-project.org/).

