## Supplementary Material for "Public perceptions of animals resemble storytelling archetypes"

Corresponding author: [tuan.nguyen@uhasselt.be](mailto:tuan.nguyen@uhasselt.be)

**The PDF file includes:**

Materials and Methods

Figs. S1 to S8

Tables S1

References

**Other Supplementary Materials for this manuscript include the following:**

Data S1 to S3

Materials and Methods

Survey design

The World Archives of Species Perception (WASP) survey was designed to capture public perceptions across a wide range of species. The WASP survey employed the contigent rating method in the stated-preferences family of method, and adopted a protocol developed to sample animal species throughout the IUCN Red List, as described in more detail in (*12*). The WASP method helps alleviate the familiarity bias that skews results toward species whose names are better-known over obscure ones, such as the species selected by researchers or the species named by respondents (*22*, *34*, *35*). The final species set of the animal survey (WASP-A) include 1,973 species from ten groups: mammals, birds, reptiles, amphibians, fishes, crustaceans, molluscs, insects, corals, and other invertebrate groups, spanning across 192 orders, 1,037 families, and 1,701 genera of the animal kingdom (*12*).

Participants rated images of animal species along six perceptual attributes: *Beauty*, *Cuteness*, *Intelligence*, *Dangerousness*, *Conservation Status*, and *Ecological Importance* (**fig. S5**). These exploratory attributes were selected from a small set of widely theorized but rarely tested factors from the public perception literature (*23*, *24*), and broadly fit within the overarching IPBES’s value typologies (i.e., instrumental and relational values, excluding intrinsic value as this is not part of human perception) and Lorimer’s three dimensions of non-human charisma (i.e., aesthetic, ecological, and corporeal charisma) (*18*, *36*). Our attribute selection strategy focuses on a minimal set of attributes representing a broad range of values and layers of perceptions that people hold for biodiversity, and thus allow the flexibility for the attributes to be studied through these frameworks. Each attribute was presented on a 9-point Likert scale, annotated with text describing the meaning of the scale values. Among the six attributes, three are dichotomous (Beauty: ugly – beautiful; Cuteness: disgusting – cute; Ecological Importance: harmful – important), with 1 represents extreme negative value and 9 extreme positive value. Dangerousness and Intelligence are one-dimensional (not dangerous – extremely dangerous; not intelligent – extremely intelligent). Conservation Status was mapped to the IUCN Red List threat categories as follows: [1 – 1.5) – Least Concern; [1.5 – 2.5) – Near Threatened; [2.5 – 4.5) – Vulnerable; [4.5 – 6.5) – Endangered; [6.5 – 8.5) Critically Endangered; [8.5 – 9] Extinct in the Wild. Perception error was calculated as the difference in category rank (LC = 1 to EW = 6) between perceived and actual status. Species with Data Deficient status were included in the sample, but were not included in the analysis of mismatched conservation status. To participate in the survey, the respondent must give consent to participate and read the survey instructions. This survey received ethical approval (REC/SMEC/2021-22/24) by the Social-Societal Ethics Committee at the corresponding authors’ institution prior to data collection.

The information on species, including taxonomic information and conservation status, was retrieved from the IUCN Red List of Threatened Species (*37*). The 1,973 species were selected following the protocol described in Nguyen et al. (*12*). Particularly, for each of the ten species groups, namely mammals, birds, reptiles, amphibians, fishes, crustaceans, molluscs, insects, corals, and other invertebrates, up to 200 species were drawn following a protocol that maximizes taxonomic distinctiveness of the sample. Other invertebrates include only 179 species having an IUCN conservation status and image available on iNaturalist, and containing arachnids (Arachnida, 49 species), sea cucumbers (Holothuroidea, 95 species), clitellate annelids (Clitellata, 4 species), millipedes (Diplopoda, 20 species), velvet worms (Udeonychophora, 5 species), horseshoe crabs (Merostomata, 4 species), sea urchins (Echinoidea, 1 species), and starfishes and allies (Asteroidea, 1 species).

Data generation process

The WASP-A survey was made available online in English starting from March 2023. Initially, we collected data through convenience sampling. We used various channels for data collection: published press releases via our institution; shared on social media and authors’ personal network; conducted physical data collection; and reached out to interested partner zoos. The convenience sampling effort results in over two-third of the total collected data points. To further improve data from underrepresented regions, we involved regional data collaborators to help guide the respondents in local languages, which resulted in one-third of the total collected data points. The data used in this analysis runs from March 2023 to the cut-off date on 14 September 2026.

Respondents and countries

Survey responses were collected from respondents across multiple continents, including Europe (n = 72,576 / 59.5%), Asia (n = 20,056 / 16.4%), Africa (n = 15,266 / 12.5%), North and Central America (n = 11,310 / 9.3%), Oceania (n = 925 / 0.75%), South America (n = 409 / 0.3%), and unidentified region (n = 1,478 / 1.2%). In total, 122,020 valid responses were obtained from 5,742 respondents (i.e., distinct browsing sessions characterized by generic IP address and browser cookies) across 84 IP-inferred countries (**fig. S6**). Respondents rated 21 species, on average (median = 10). Although the responses were concentrated in Europe, patterns in perception ratings show high consistencies and similarities across continents (**fig. S6**). The global maps in **figure S6** uses Equal Earth projection and was created using package ‘*sf*’ in R (*44*, *45*).

Taxonomic tree visualization

The taxonomic tree (**Fig. 2**) showing the phylogenetic relationships among the 192 animal orders included in this analysis was created with the Open Tree of Life (*38*) using the package ‘rotl’ in R (*39*). The tree was generated using one species from each of the 192 orders as a tip, selected from the 1,973 species in WASP-A. Due to compatibility issues in matching species to the Open Tree of Life, 42 species (**Data S3**) were not included in the synthetic tree visualization but were included in all other analyses.

Perception archetype identification

The goal of this task is to identify different perception areas (i.e., archetypes) and the type of species falling into these areas. To accomplish this, we first examined how the six perception attributes covaried by performing Principal Component Analysis on the species-aggregated 1,973 × 6 data matrix. The PCA was performed on standardized ratings (i.e., on the correlation matrix). We focused interpretation on the first three components, which together explained >87% of total variance.

PC1 (51.57% of variance) loaded strongly and positively on Beauty, Cuteness, Intelligence, perceived Conservation Status, and Ecological Importance (0.903, 0.881, 0.772, 0.678, 0.667, respectively), while Dangerousness loaded near zero (-0.029). This component separated widely appealing species from obscure ones. PC2 (21.85% of variance) exhibited strong positive loading on Dangerousness (0.959) opposing negative loadings on Beauty and Cuteness (-0.214, -0.280), with Intelligence and perceived Conservation Status loading positively (0.333, 0.387). PC2 captured the perceptual distinction between dangerous and cute species within charismatic taxa. PC3 (13.93% of variance) opposed perceived Ecological Importance and perceived Conservation Status (0.620, 0.413) against Intelligence and Cuteness (-0.407, -0.301), contrasting species seen as ecologically important and threatened with intelligent and cute ones. Together, the three components explained 87.35% of the variance. We repeated this analysis on the respondent-level (full) dataset, and observed high congruence of the three principal components (Tucker's congruence φ = 0.98 for PC1, 0.95 for PC2, 0.94 for PC3) (**fig. S3**).

Next, to identify perception archetypes, we applied K-means clustering to the six standardized mean ratings of 1,973 species, using 25 random starts and 100 maximum iterations to ensure convergence. The elbow analysis of within-cluster sum of squares suggested the optimal number of clusters ranges between four and six. We compared the cluster profiles of solutions ranging from four to ten clusters, and manually selected k = 6 as the largest number at which the archetypes are meaningful and interpretable. We characterized these archetypes by computing cluster-mean ratings across the six perception attributes and identifying representative species heuristically according to each archetype’s defining features. For example, the archetype with high ratings on Beauty, Cuteness, Intelligence and Dangerousness was named the ‘Heroine’, while the archetype with the lowest ratings across attributes was named the ‘Wallflower’, indicating species that are easily overlooked but may play important roles in the ecosystems. The six archetypes (‘Heroine’, ‘Princess’, ‘Villainess’, ‘Average’, ‘Steward’, and ‘Wallflower’) take the feminine form of typical storytelling characters where possible, as no gender-neutral name is available for all archetypes.

Robustness of the archetypes

We performed two robustness checks to assess whether the perception archetypes remain consistent across a range of alternative clustering approaches. Perception archetypes derived from species mean ratings formed a smooth continuum rather than distinctive clusters. This is expected, as averaging across respondents draws the mean values toward the center of the rating scale. Therefore, we consider an archetype stable if alternative approaches result in similar perception profiles and these profiles contain similar species.

In the first robustness check, we examined 54 alternative clustering solutions, combining 11 clustering approaches with five numbers of clusters (k = 4 to k = 8) and excluding the original solution (k-means on the six standardized ratings and k = 6). Nine approaches applied k-means, Ward, or k-medoids (*40*), to one of three input spaces (the first two PCs, the first three PCs, or all six standardized ratings). The remaining two applied Latent Profile Analysis to the six mean ratings, fitting Gaussian finite mixture models with either one covariance matrix shared by all profiles (mclust option ‘EEE’) or a separate covariance matrix for each profile (mclust option ‘VVV’), allowing the ratings to correlate within profiles. The analysis was conducted in R using packages ‘cluster’ (*41*) and ‘mclust’ (*42*). Each archetype was compared with the most similar cluster in terms of profile distance (calculated using root-mean-square deviation across the six ratings, in Likert points), profile shape (calculated using Tucker’s congruence φ on standardized mean ratings), and the shared species overlap (calculated using Jaccard index) (**fig. S8**).

Three of the six archetypes (the Princess, the Villainess, and the Wallflower) had closely matched profiles in 93-100% of the 54 alternative clustering solutions. Their most similar profiles differed by a median of 0.10 to 0.20 rating points, well smaller than the distance among neighboring archetypes (0.47 to 0.87 rating points) and have moderate species overlap (median Jaccard 0.62 to 0.68) (**fig. S8**). In 98–100% of the solutions, the most similar profile also contained the largest share of the archetype’s species. The recovery of the two closest archetypes, the Average and the Steward, depended on the number of PCs examined. In all 15 solutions based on the first two PCs, both were matched to the same cluster, so that the Average was recovered (13 of 15) but the Steward was not. When PC3 or all six ratings were included, the Steward separated from the Average (32 of 39 solutions, including all 10 Latent Profile Analysis solutions), consistent with its profile being defined by PC3. Similarly, the Heroine, closely situated to the Princess, often merged into the Princess when k ≤ 5 (recovered in 4 of 22 solutions), but separated in most alternatives with k ≥ 6 (27 of 32). It was set apart by a small subset of species perceived as more dangerous, primarily highly charismatic megafauna such as the African elephant, gorilla, orca, and black rhinoceros.

In the second robustness check, we replicated the main configuration on 500 bootstrap resamples of the respondents drawn with replacement. The archetypes were recovered in 83% (Heroine) to 100% of the 500 resamples (**fig. S7**). Median profile distances were between 0.08 and 0.15, and median Jaccard was between 0.50 and 0.73. The Heroine shared its matched cluster with another archetype in 12% of the resamples.

Overall, we conclude that these archetypes are stable across alternative clustering approaches and respondent resampling, although species situated along the borders may shift between archetypes.

Estimated mean ratings of taxa

We employed a linear mixed-effects regression with a taxonomy fixed effect and a respondent random intercept to compare estimated marginal means across taxonomic groups. This approach allows us to account for our survey design where respondents rate randomly shown images of selected species. Specifically, the estimated marginal means were derived from the regression:

$$\begin{aligned} Attribute_{ips} \sim\delta*{Taxonomy}_{s}+u_{p}+\varepsilon_{ips}\#\left( 1 \right) \end{aligned}$$

where *Attribute* is one of the six attributes measured in the WASP database, *Taxonomy* is the fixed-effect grouping variable capturing the species grouping level of interest (i.e., animal group, class, order, etc.), and $u_{p}$ is a respondent-level random intercept capturing each respondent's broad rating tendency (e.g., a general tendency to rate all species consistently higher or lower). The subscripts *i*, *p*, and *s* represent the observation, respondent, and the species grouping level, respectively. The random intercept is assumed normally distributed with mean zero, $u_{p} \sim N(0, \sigma_{u}^{2})$, and was estimated via restricted maximum likelihood. Pairwise contrasts ($\deltaₛ - \deltaₛ'$) are then calculated for all possible pairs of *s* using estimated marginal means (i.e., predicted means derived from the regression models), with degrees of freedom and standard errors reported where necessary.

Correlation analysis of attributes

To test whether perceptions of species appearance (Beauty, Cuteness, Dangerousness, and Intelligence) are predictors of respondents’ judgement of their perceived Ecological Importance and Conservation Status, we considered three regression models to account for varying effect structures of species and respondents. The models include: (1) a two-way fixed-effects model with species and respondent fixed effects; (2) a mixed-effects model with species fixed effects and respondent random effects; and (3) a two-way random effects model in which its aesthetic predictors were decomposed into its species-level mean (between-species component) and each respondent’s deviation from that mean (within-species component), following the Mundlak correction (*13*), as an alternative approach in cross-section data analysis (*43*).

Models (1) and (2) both specify species as a fixed effect, which fully absorbs all between-species variance. The two-way fixed effects in model (1) provide conservative and consistent estimates of the expected associations, since it controls for unobserved confounders that vary along respondent-specific rating tendencies (e.g., a person with general interest in all animals) and species-specific factors (e.g., universal perception of a species). However, the coefficients for species aesthetics in both models are identified exclusively from within-species variation (i.e., differences between respondents rating the same species) and thus cannot estimate whether aesthetic traits are associated with perception at the species level. The Mundlak decomposition in model (3) addresses this by treating species as a random intercept, and explicitly modeling the within- and between-species components of each predictor as separate fixed effects. The within-species components in model (3) are by design comparable to the species aesthetic coefficients in models (1) and (2), while the between-species components allow further comparison between species. We therefore report all model results but treat model (3) as our primary specification for interpretation.

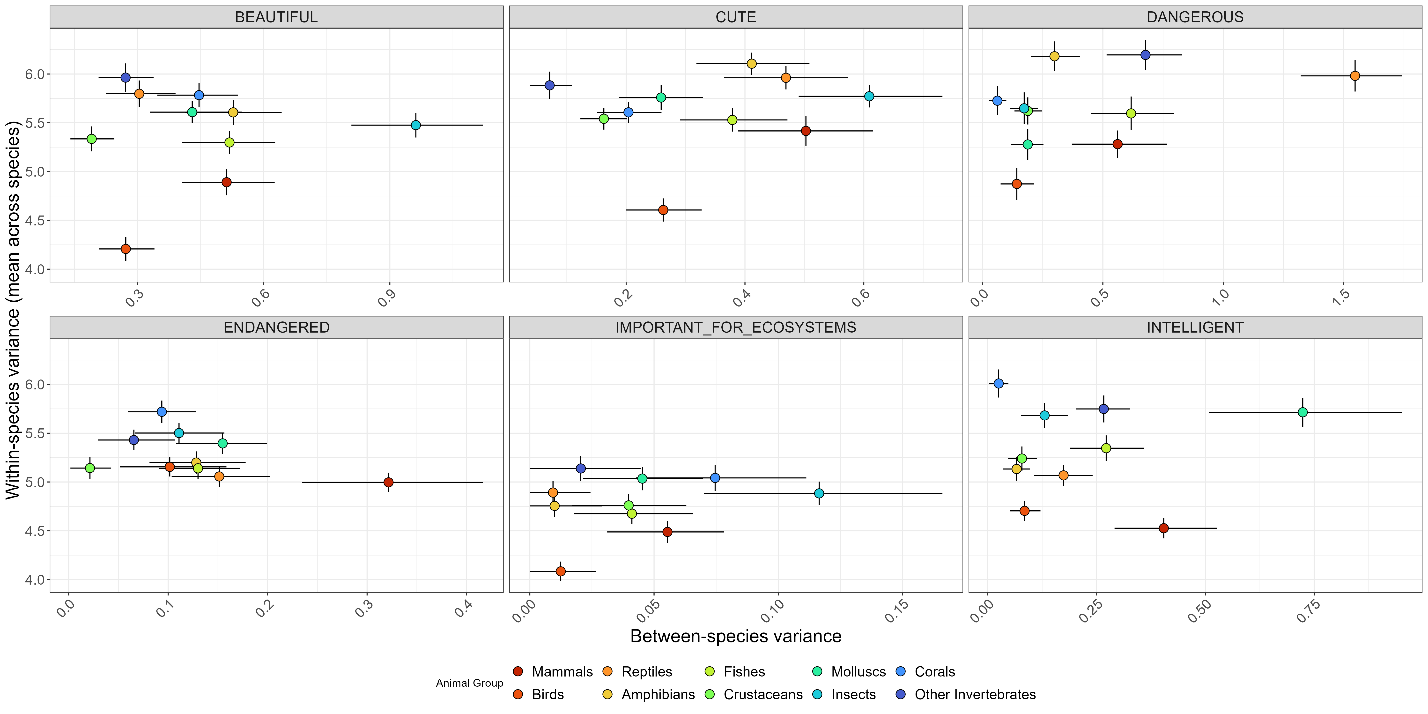

Fig. S1. Within-species variance in ratings exceeds between-species variance across animal groups. Each panel shows one attribute, and each point one animal group. The *x* axis shows between-species variance (i.e., the variance of species mean ratings within a group); the *y* axis shows within-species variance (i.e., the variance of ratings among respondents for the same species, averaged across species in the group). Variances are in squared rating units (1 to 9 scale). Axes are scaled independently to show differences among groups. Error bars are 95% confidence intervals. For each attribute, certain animal groups stand out with distinctive within- or between-species variance, such as higher between-species variance in Beauty ratings of insects, or higher between-species variance in Intelligence ratings of molluscs.

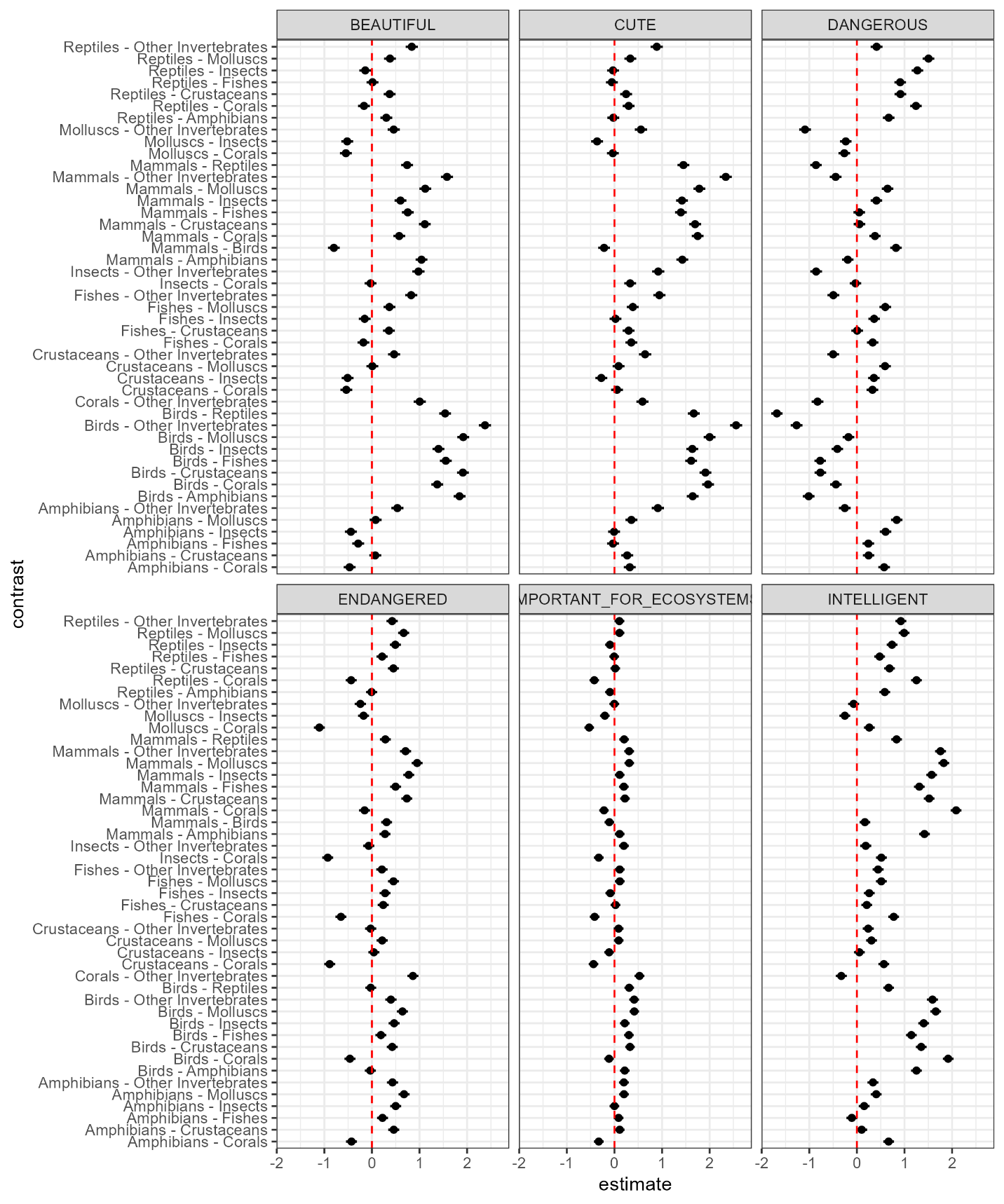

**Figure** **S2. Pairwise EMM contrasts at major species group level computed from the mixed-models.** Error bars denote 99.9% confidence interval. Tukey adjustment for multiple pairwise comparisons was employed.

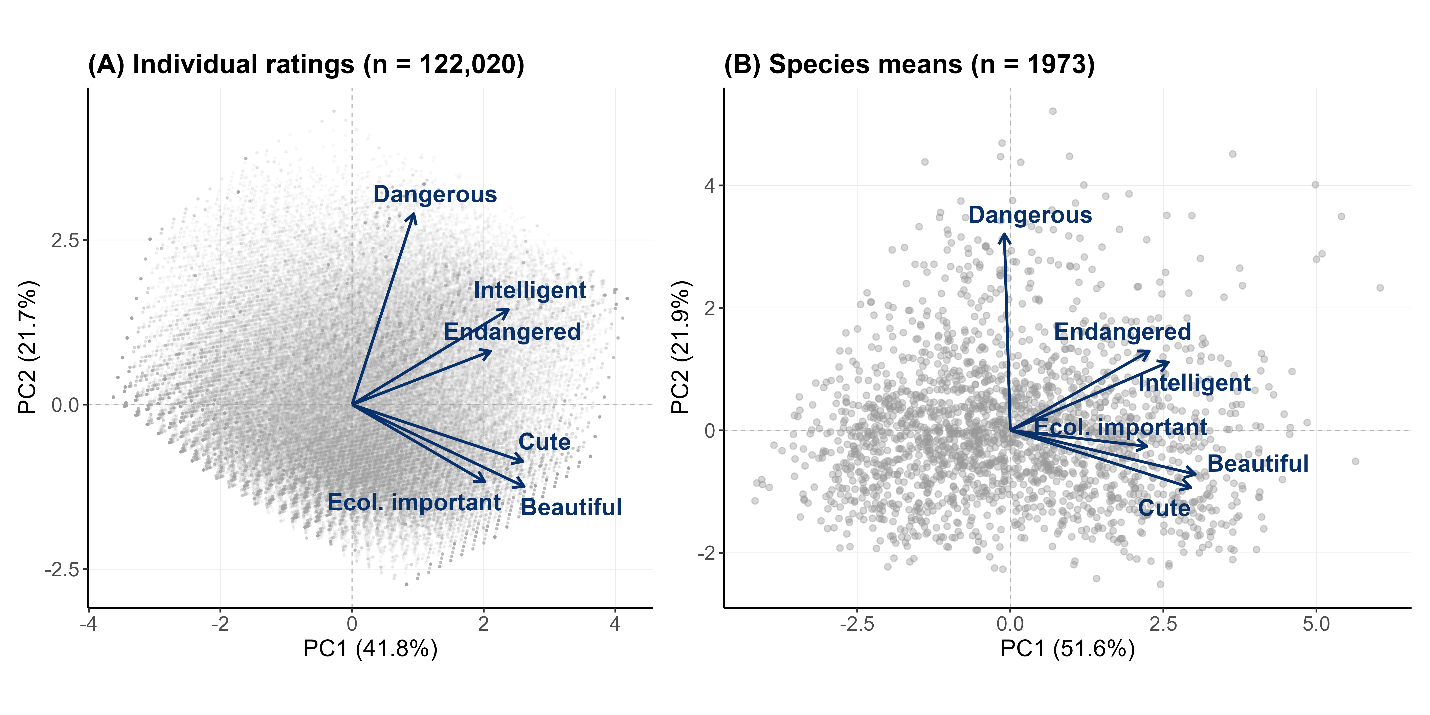

**Figure S3. Biplots showing the first two dimensions (PC1 x-axis; PC2 y-axis) of the PCA performed on the full (A) and species-aggregated (B) dataset over six perception attributes.** Grey points are the scores of individual ratings (A) or species (B) on the first two principal components. Arrows show attribute loadings. Axis labels give the percentage of variance explained by each component. Because the sign of a principal component is arbitrary, the components in (A) were reflected where needed to match the orientation in (B). This does not change loadings or variance explained. Loadings were highly congruent between the two biplots (Tucker's congruence coefficient φ = 0.98 for PC1 and 0.95 for PC2).

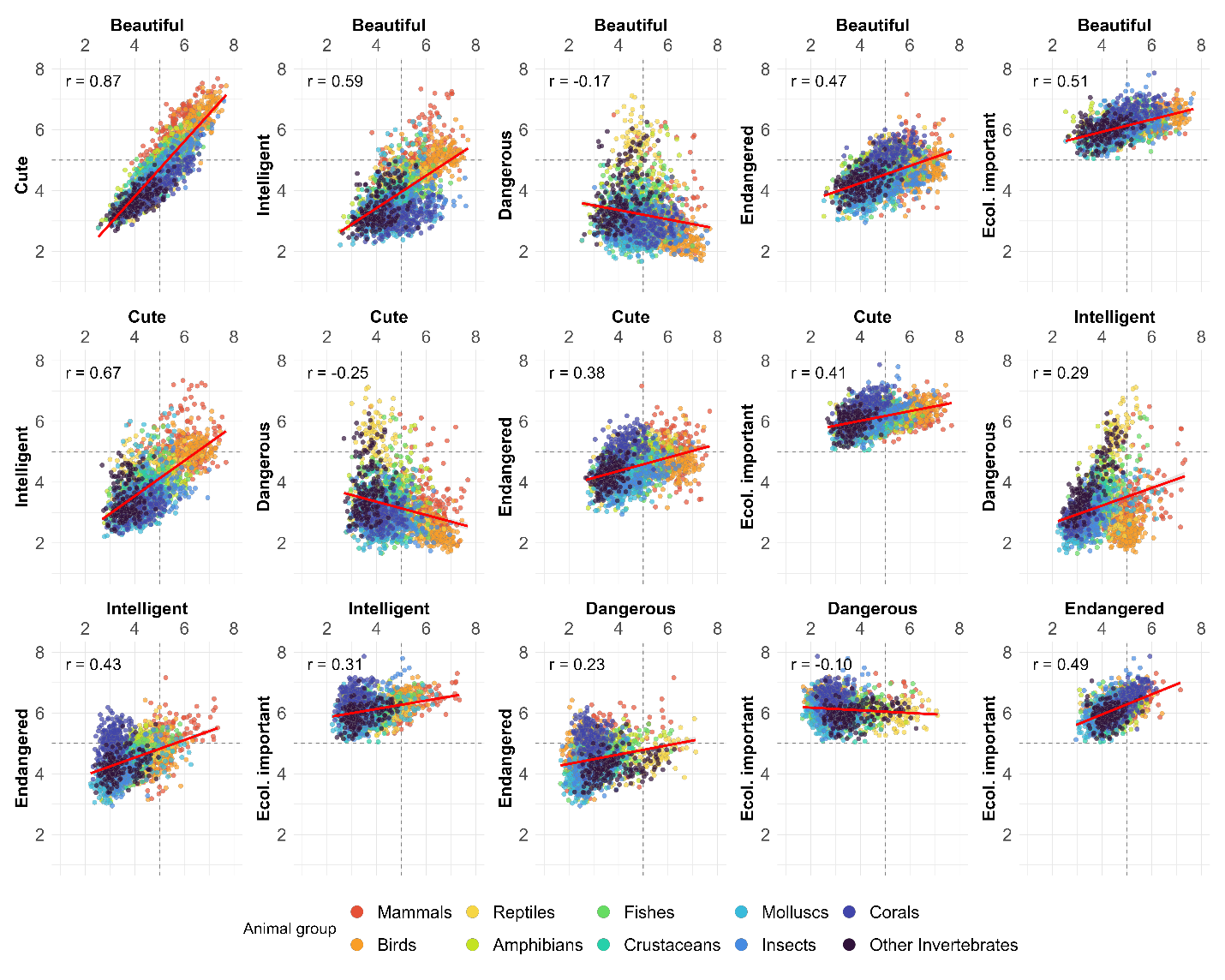

Figure S4. Pairwise correlations among perceived species attributes. Each panel shows one pair of the six attributes: Beauty, Cuteness, Dangerousness, Intelligence, perceived Conservation Status, and perceived Ecological Importance. Each scatter point denotes a species average rating (*n_s_* = 1,973 species). Point color shows the animal group. Dashed lines mark the rating scale midpoint. Red lines are fitted ordinary least-squares across all species to show the overall direction of the associations. Values in each panel are Pearson correlation coefficients (*r*) computed on the species means.

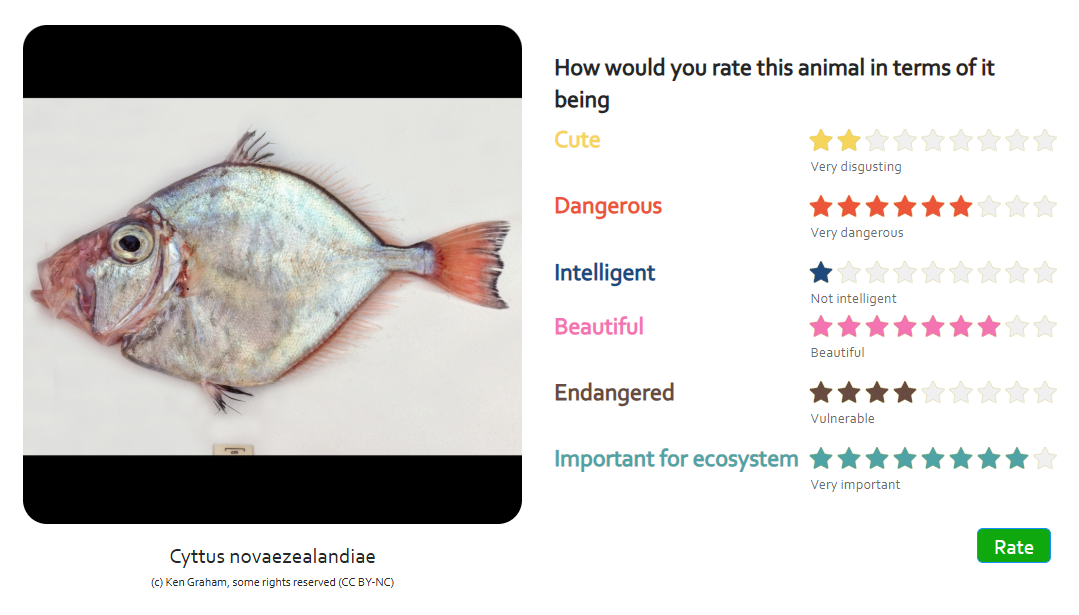

**Figure S5. WASP-A online survey.** The snapshot shows the survey interface, including a species image, scientific names, and set of six perceptual attributes the respondents are asked to rate. Rated attributes are accompanied with labelled text to guide respondents on the expected interpretation for each attribute’s rating scales. The survey is available at: http://wasp-project.net/survey

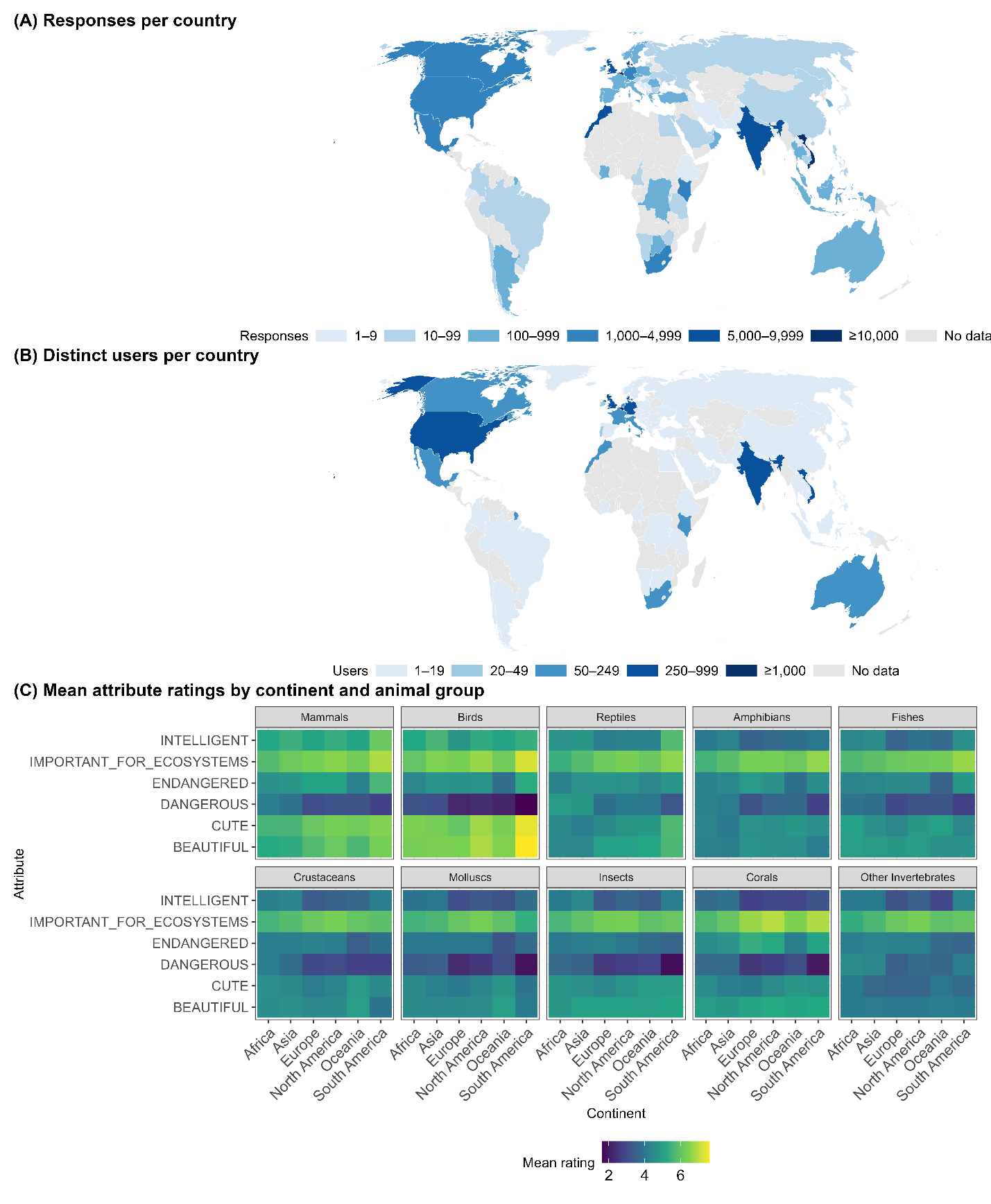

**Figure S6. Geographic distribution of responses, respondents, and mean attribute ratings.** Countries are shaded by the number of responses (Panel A) and respondents (B) with darker shade denoting a higher number. Light gray marks countries without observations. Each response was assigned to a country based on the inferred general IP address of the respondent. Heatmap shows the mean attribute ratings by continent and for each animal group (Panel C).

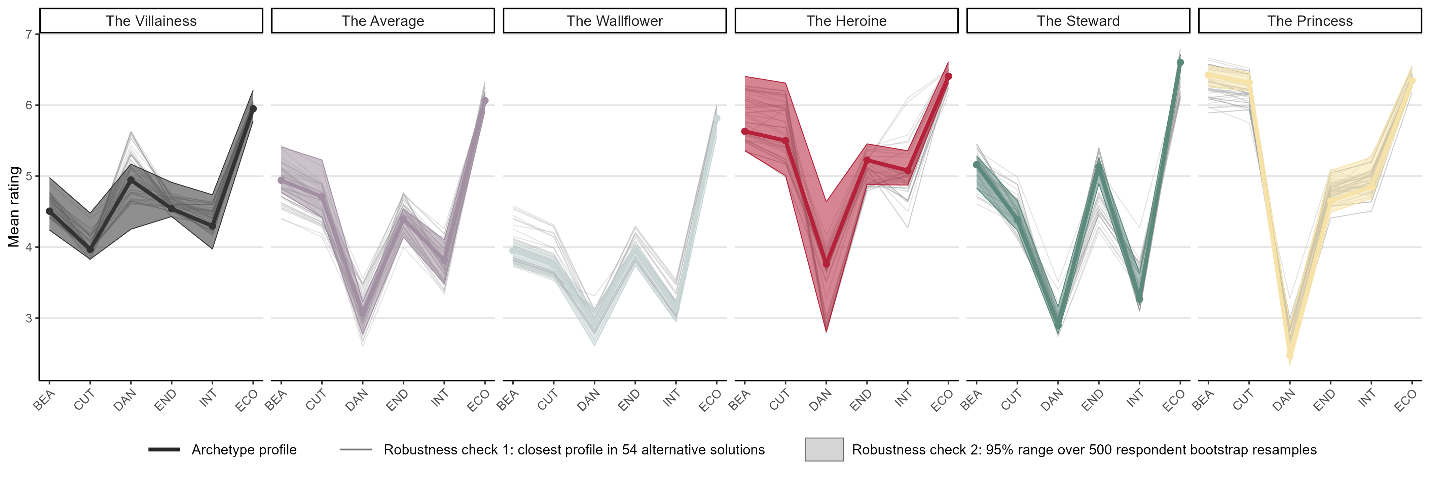

**Fig. S7. Stability of the six perception archetype profiles.** The five perception archetypes’ mean ratings are compared against that of 54 alternative solutions and respondent resampling bootstraps. Each panel shows one archetype’s mean ratings on the six perception dimensions (BEA, beauty; CUT, cuteness; DAN, dangerousness; END, perceived conservation status; INT, intelligence; ECO, ecological importance), on the 1–9 rating scale. Colored lines show the archetype profiles from the original approach (k-means on six standardized attributes with k = 6). Grey lines show, for each of the 54 alternative clustering solutions, the profile of the cluster most similar to the archetype (robustness check 1). Shaded bands show the 95% range of each archetype profile across 500 respondent bootstrap resamples (robustness check 2).

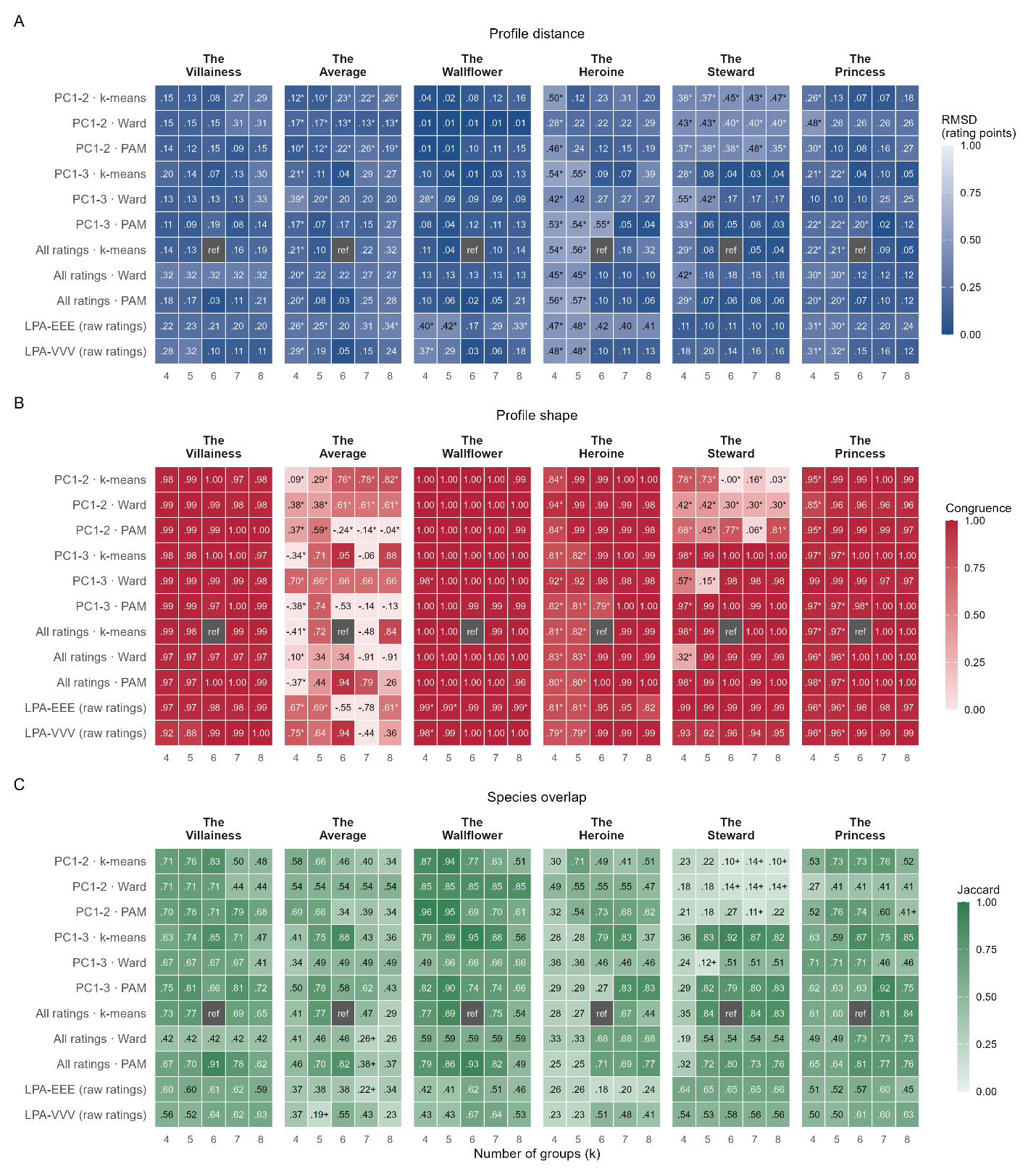

**Fig. S8. Comparison of the six perception archetypes across profile distance, profile shape, and species overlap.** Each row is one clustering approach using k-means, Ward’s hierarchical clustering or partitioning around medoids applied to PC1–2, PC1–3 or all six standardized ratings, and Latent Profile Analysis with equal [EEE] or class-specific [VVV] covariance matrices applied to the raw ratings. Within each archetype, columns show the number of clusters (k = 4 to k = 8). Each cell compares the archetype with its most similar profile from an alternative approach. “ref” marks the original solution (k-means on six standardized attributes with k = 6). (A) Profile distance: root-mean-square deviation (RMSD) between the six mean ratings, in rating points. (B) Profile shape: Tucker’s congruence φ between the standardized profiles; values below 0 are shown in the lightest shade. (C) Species overlap: Jaccard index comparing the species overlap between the archetype and its most similar profile from alternative solutions. Darker cells indicate closer agreement. Asterisks ‘*’ (in panels A and B) mark solutions in which two archetypes were matched to the same cluster; plus signs ‘+’ (in panel C) mark solutions in which another cluster contained more of the archetype’s species. Values are shown without the leading zero.

**Table S1.** **Associations of aesthetic attributes with perceived Ecological Importance and Conservation Status.** The table shows the coefficients and standard errors in brackets for Beauty, Cute, Intelligent, and Dangerous from three models. The models include a two-way fixed-effects model (FE); a mixed-effects model with species fixed effects and a respondent random intercept (Mixed); and a two-way random-effects model with Mundlak decomposition (each independent attribute is decomposed into a within-species and between-species components) (Mundlak). For the Mundlak models, between-species estimates were shown as separate rows.

|  | Ecological importance | | | Conservation status | | |
| --- | --- | --- | --- | --- | --- | --- |
|  | FE | Mixed | Mundlak | FE | Mixed | Mundlak |
| Beauty | 0.132 *** | 0.138 *** | 0.138 *** | 0.162 *** | 0.167 *** | 0.167 *** |
|  | (0.007) | (0.003) | (0.003) | (0.007) | (0.003) | (0.003) |
| Beauty (between) |  |  | 0.122 *** |  |  | 0.228 *** |
|  |  |  | (0.014) |  |  | (0.019) |
| Cute | 0.068 *** | 0.072 *** | 0.072 *** | 0.041 *** | 0.039 *** | 0.039 *** |
|  | (0.006) | (0.003) | (0.003) | (0.006) | (0.003) | (0.003) |
| Cute (between) |  |  | 0.022 |  |  | -0.000 |
|  |  |  | (0.016) |  |  | (0.022) |
| Intelligent | 0.115 *** | 0.116 *** | 0.115 *** | 0.106 *** | 0.114 *** | 0.114 *** |
|  | (0.008) | (0.003) | (0.003) | (0.007) | (0.003) | (0.003) |
| Intelligent (between) |  |  | 0.127 *** |  |  | 0.114 *** |
|  |  |  | (0.014) |  |  | (0.020) |
| Dangerous | 0.002 | -0.005 | -0.005 * | 0.117 *** | 0.123 *** | 0.123 *** |
|  | (0.007) | (0.002) | (0.002) | (0.008) | (0.003) | (0.003) |
| Dangerous (between) |  |  | -0.036 *** |  |  | 0.135 *** |
|  |  |  | (0.010) |  |  | (0.014) |
| R² (overall) | 0.620 | — | — | 0.546 | — | — |
| R² (marginal) | — | 0.099 | 0.092 | — | 0.123 | 0.123 |
| R² (conditional) | — | 0.541 | 0.543 | — | 0.431 | 0.448 |
| Species | FE | FE | RE | FE | FE | RE |
| Respondent | FE | RE | RE | FE | RE | RE |
| N | 122020 | 122020 | 122020 | 122020 | 122020 | 122020 |
| AIC | 436335 | 444393 | 443294 | 474070 | 479503 | 479052 |
| BIC | 511291 | 463613 | 443430 | 549026 | 498723 | 479188 |
| *** p < 0.001; ** p < 0.01; * p < 0.05 | | | | | | |

Data S1. Estimated marginal means at order level

This file contains tabulated data on estimated marginal means and 99.9% confidence intervals of the six perception attributes for each animal order.

Data S2. Species image sources and credits

This file contains image source and license for each of the 1,973 species.

**Data S3. List of missing species from the taxonomic tree matching**

This file contains a list of 42 species that could not be matched to to the taxonomic tree in Figure 2.
